# Seeing ancestral birds and plants

**DOI:** 10.64898/2026.12.28.777190

**Authors:** Auguste Genovesio

## Abstract

No one has seen the ancestors of living species, yet their appearance survives, in part, in their descendants. So far, ancestral appearance has been inferred one coded character at a time. Here we measure whole-organism appearance in 11.4 million iNaturalist images of 44,000 species of birds and plants with a self-supervised vision model (DINOv3), reconstruct it at every node of the genetic trees of 19,500 of these species, and render each ancestor as an image with a diffusion generator. Appearance follows the tree: images alone recover genera, families and orders, carry body proportions and reveal mimicry that body measurements miss, and the tree predicts unseen and recently extinct species. One ratio, of uncertainty to distinctness, tells which ancestors can be trusted: in simulations with known ancestors, those it accepts are closer to the truth than the average species in 94–100% of cases, even when the model of evolution is wrong. Lineages can be read back for about twenty million years in birds and ten in plants; deeper, living species retain little information, which fossils and measured traits help to supply. Images alone place the ancestor of Darwin’s finches on the small-beaked side, consistent with the beak gene ALX1. The AncestralView website lets anyone explore these reconstructions.

## Introduction

What did the ancestor of a hummingbird, a penguin or a rose look like? Reconstructing ancestors is a central task of comparative biology. Gene sequences are reconstructed site by site, and some ancestral proteins have even been made and tested in the laboratory (Thornton 2004). Appearance, however, has mostly been reconstructed one trait at a time, such as a discrete character or body size, and validated where possible on held-out species or fossils. The most ambitious reconstructions still rest on coded characters or a few measured shapes: 4,541 anatomical characters for the ancestor of placental mammals (O’Leary et al. 2013), a few dozen characters for the ancestral flower (Sauquet et al. 2017), three-dimensional bill shapes of 2,028 birds (Cooney et al. 2017). Deep learning has begun to measure appearance from images, for mimicry in two butterflies (Hoyal Cuthill et al. 2019), to draw a few hundred living species (Elhamod et al. 2023; Khurana et al. 2024) and to reconstruct ancestral states of 198 birds in the space of a species classifier, without rendering them (Sun 2026). The appearance of whole organisms, as an observer would see them, has not yet been reconstructed and drawn at every ancestor of a large dated tree, with its uncertainty, because it was never measured at that scale.

Two developments make this possible. iNaturalist now holds millions of research-grade images of most birds and tens of thousands of plants, and self-supervised models such as DINOv3 (Siméoni et al. 2026) describe shape, colour and texture without labels, hence without taxonomy. Averaged over many images, this description becomes a profile of a species that can be placed on a dated tree like any quantitative trait, and a generator conditioned on it can turn any point of that space, including an ancestor, back into an image. We combine these elements in a method, AncestralView, and ask whether appearance follows the tree, whether the tree predicts unseen species, and whether reconstructed ancestors can be drawn and trusted. Birds and plants (single flowers and leaves) serve as two independent replicates; reference trees come from genetic data only, so that comparison with images is not circular, and every prediction is tested on data held out from the reconstruction. The AncestralView website (https://biocompibens.github.io/ancestral-view-site/) extends these trees with species placed by taxonomy, to 6,680 species of birds, 15,562 of plants seen by their flowers and 9,754 by their leaves. There, anyone can view each ancestor and follow any lineage through time.

## Results

### 1. Millions of images give each species a profile that the generator can draw

AncestralView works in three steps (**Fig. 1a**). Each bird, flower or leaf is cut out of its image, set on a white background and encoded by DINOv3 into 1,024 numbers; a species is the mean of its images. The dated genetic tree is placed in this space, and every ancestor is estimated from all its descendants under Brownian motion (Felsenstein 1985), in all 1,024 dimensions at once and with its uncertainty. A diffusion generator, trained on every harvested image and also given the pose of each bird or the axis of each flower or leaf, turns any point back into an image, so that every ancestor of birds and seed plants can be drawn (**Fig. 1b, c**) and a lineage followed frame by frame in one pose.

**Figure 1.**
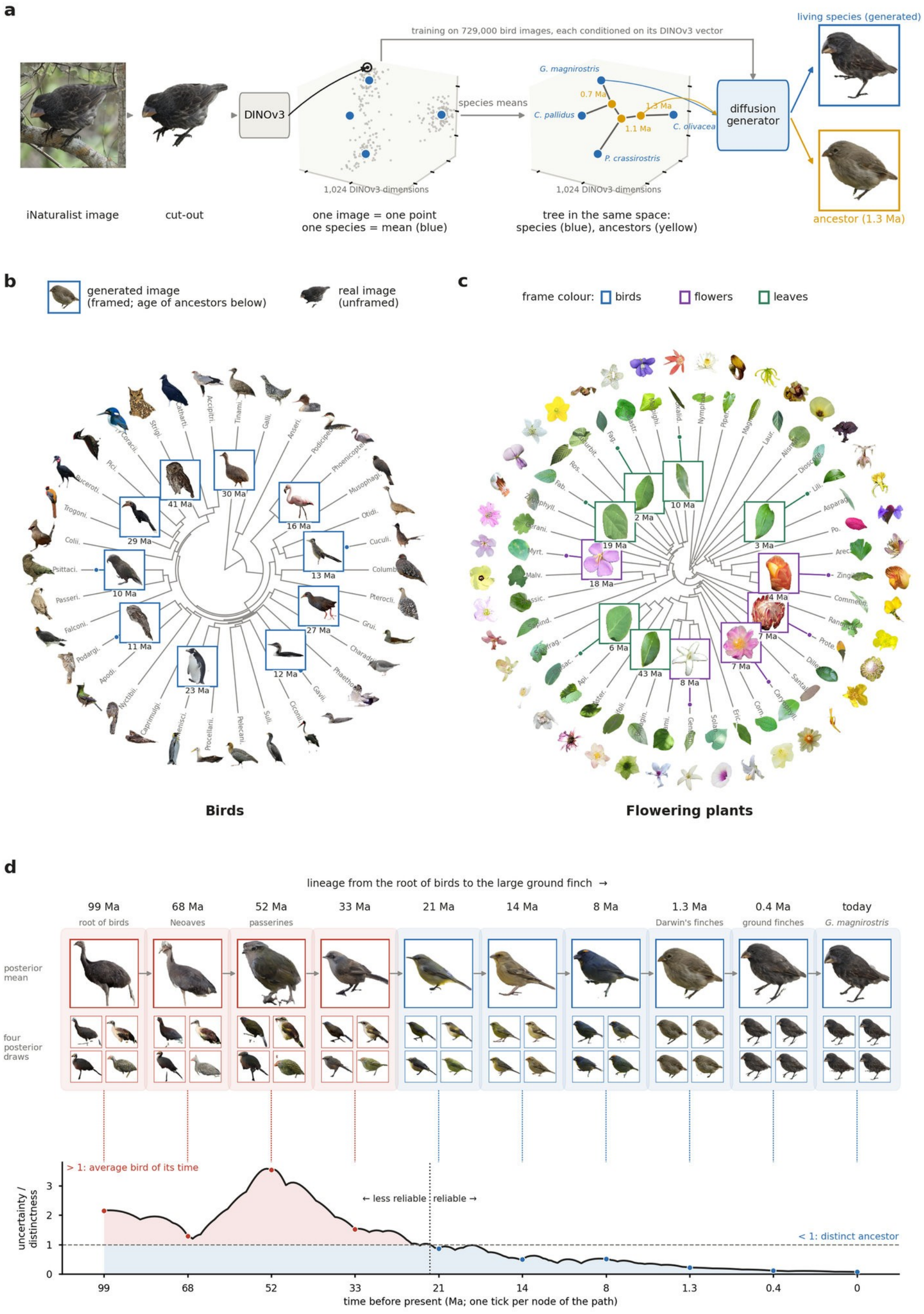
From images of living species to images of their ancestors. a, Pipeline: an iNaturalist image is cut out and encoded by DINOv3 as one point of a 1,024-dimensional space; species are the means of their images (blue), ancestors are estimated on the dated genetic tree (yellow), and a diffusion generator turns any point into an image. b, c, Birds and seed plants: one real image per order (outer ring) and, framed, the oldest ancestor of each order that stands out from the average species (uncertainty / distinctness < 1), with its age. d, Path from the root of birds (99 Ma) to Geospiza magnirostris: posterior mean (large) and four posterior draws (small) at each node, and the uncertainty / distinctness ratio below; ancestors older than about 21 Ma (ratio > 1, red) are close to the average bird. Framed images are generated and unframed images real, here and in all figures; real images under CC0 or CC BY (**Supplementary Table S2**).

From 1.6 million bird images of 6,922 species and 16.2 million plant images of 37,784 species, an automatic chain kept 769,781 birds, 3.5 million flowers and 2.1 million leaves, removing hands, cages, herbarium sheets, landscapes and cut or blurred objects; no image is stored, only its profile and a compressed code (see Materials and Methods; **Supplementary Fig. S1**; **Supplementary Fig. S2**; **Supplementary Fig. S3**; **Supplementary Fig. S4**; **Supplementary Fig. S5**). Twenty images are enough: their mean is closer to the species’ own reference than to any other species in about 99% of cases (**Supplementary Fig. S6**). The analysis trees hold the species with at least 20 images and a molecular placement: 6,189 birds on Aves 1.7 (McTavish et al. 2025), 9,849 flowers and 6,971 leaves on GBOTB (Smith & Brown 2018), with some species held out to test predictions (**Supplementary Fig. S7**; **Supplementary Table S1**).

The generator reads this space faithfully. An image generated from a species profile is recognised as that species by DINOv3 in 94% of cases, more often than a real image (81%), because it shows the typical form of the species. Judged without DINOv3, 95–97% of generated images fall within the distribution of the real training crops (Fréchet distances of 11–20 against 7–11 between two real sets); for held-out species, never seen in training, an image generated from the DINOv3 vector of a single real image lies almost as close to other real images of these species as a second real sample does (Fréchet distance 7.0–10.5 against 6.5–9.9), 79–97% of generated ancestors stay within it, losing diversity as they get older, an encoder trained without labels recognises the family of held-out species from generated images at least as often as from real ones, and a dedicated classifier still separates generated from real crops in 65–82% of cases (**Supplementary Fig. S8**; **Supplementary Table S3**). Asked for points half-way between birds of different orders, the generator draws whole birds that copy no training image and lie further from any living species than 95% of images generated from real species in 90% of cases, which is what an ancestor requires (**Supplementary Fig. S9**); between two living species, it changes only what differs, such as the beak that deepens from the small to the large ground finch (**Supplementary Fig. S10**).

Read along the tree, the images tell familiar stories: flamingos descend from a grebe-like bird, penguins from a petrel-like seabird, hummingbirds from a swift-like bird. The tree also tells how far back such images hold: on the path from the root of birds to the large ground finch, ancestors older than about 21 million years remain close to the average bird of their time (**Fig. 1d**).

### 2. Appearance follows the tree of life and singles out convergence and mimicry

Species that split longer ago look more different, in birds and in plants (**Fig. 2a, b**). In birds, the distance between profiles rises with the age of the common ancestor (Spearman ρ = 0.37; Mantel P = 0.005), fast over the first 15 million years and then slowly as it saturates, while measured along the cloud of species it grows as expected under Brownian motion (**Supplementary Fig. S11**b); plants show the same rise, more weakly, over 325 million years. A multivariate test confirms the signal in all three sets (K = 0.20 in birds and about 0.01 in plants, about five times its value with tips shuffled but far below the 1 expected under Brownian motion; Adams 2014; P = 0.001; **Supplementary Table S4**), and each of the 50 leading directions of appearance has a strong phylogenetic signal (median Pagel’s λ 0.95 in birds and 0.90 in plants; **Supplementary Fig. S11**a). Without any tree, the nearest species of a bird belongs to the same genus in 66% of cases (0.13% by chance), the same family in 89% and the same order in 99%; flowers do almost as well and leaves less so (**Fig. 2c**). Profiles also carry the body plan: for whole families never used in training, a linear model predicts beak, wing, tail and tarsus lengths and body mass measured on museum specimens (AVONET; Tobias et al. 2022), explaining 62–85% of their variation, ratios included (**Fig. 2d**).

**Figure 2.**
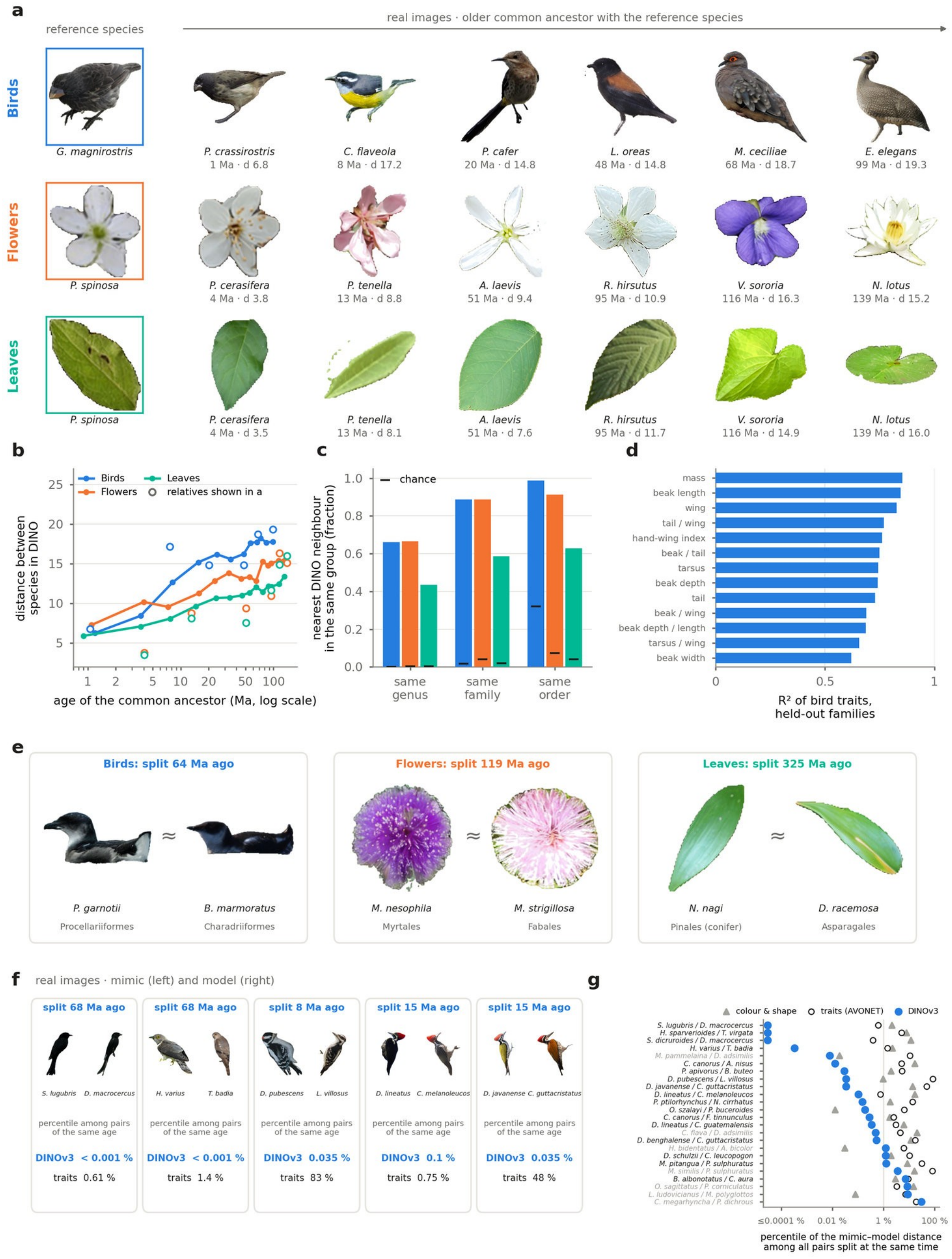
Appearance follows the tree of life. a, Relatives that share an older common ancestor with a reference species (coloured frame) look less alike; age of the common ancestor (Ma) and DINO distance d. b, Distance between species against the age of their common ancestor. c, Share of species whose nearest DINO neighbour is in the same genus, family or order (dashes: chance). d, AVONET traits predicted from profiles for held-out families (ticks: shuffled traits). e, Convergent pairs from different orders. f, g, Mimic–model pairs: percentile of their distance among pairs of the same age, in DINOv3, AVONET measurements (open circles) and colour and shape descriptors (grey triangles); vertical line, 1%. All images in this figure are real (CC0 or CC BY; **Supplementary Table S2**).

The rare disagreements with the tree are convergences. For 1.2% of bird species the nearest profile belongs to another order, and these pairs share lifestyle and diet far more often than random pairs (79% against 29% and 56% against 16%), like the Peruvian diving petrel and the marbled murrelet (**Fig. 2e**); leaves converge four times more often than flowers (**Supplementary Fig. S12**). Mimicry is the extreme case. Of 17 established mimic–model pairs from the literature, 14 are closer in DINOv3 than 99% of the pairs of species that split at the same time, against 3 in eight body measurements, 2 in 116 hand-made descriptors of colour and shape and 8 with another unsupervised encoder (**Fig. 2f, g**); the downy woodpecker is closer to the hairy woodpecker than 99.97% of the pairs that split 8 million years ago, while their measurements are ordinary, and the other species of the mimic’s genus lie further from the model. Without being told, profiles rank the large hawk-cuckoo and the besra 5th among 15.4 million pairs of old lineages, beside known convergences and new candidates such as the Asian koel; brood parasites stand out as a group (P = 0.004); and for 14 of the 17 pairs the reconstruction places the resemblance on the mimic’s own lineage.

### 3. The tree predicts what unseen and extinct species look like

The tree predicts a species before it is seen. For 303 held-out birds, the profile predicted where the hidden branch joins the tree points the right way (median cosine 0.87 with the true profile, both taken from the average species), better than the mean of the closest relatives or of the genus, and the true species is typically the fourth closest among 6,189; flowers and leaves are predicted as well, shuffled species give nothing (**Fig. 3a**), and images generated from the predictions are recognised as the right species, among the top five, in 57% of cases (**Fig. 3b**). The prediction fades with isolation: with whole genera hidden the cosine falls to 0.76 in birds, 0.64 in flowers and 0.53 in leaves, which is where the tree adds most over the closest relatives, and with whole families hidden it explains 15% of the variation (**Fig. 3c**). A hidden family is an ancestor seen only from its cousins, and this sets the scale for what living species can tell about deep ancestors.

**Figure 3.**
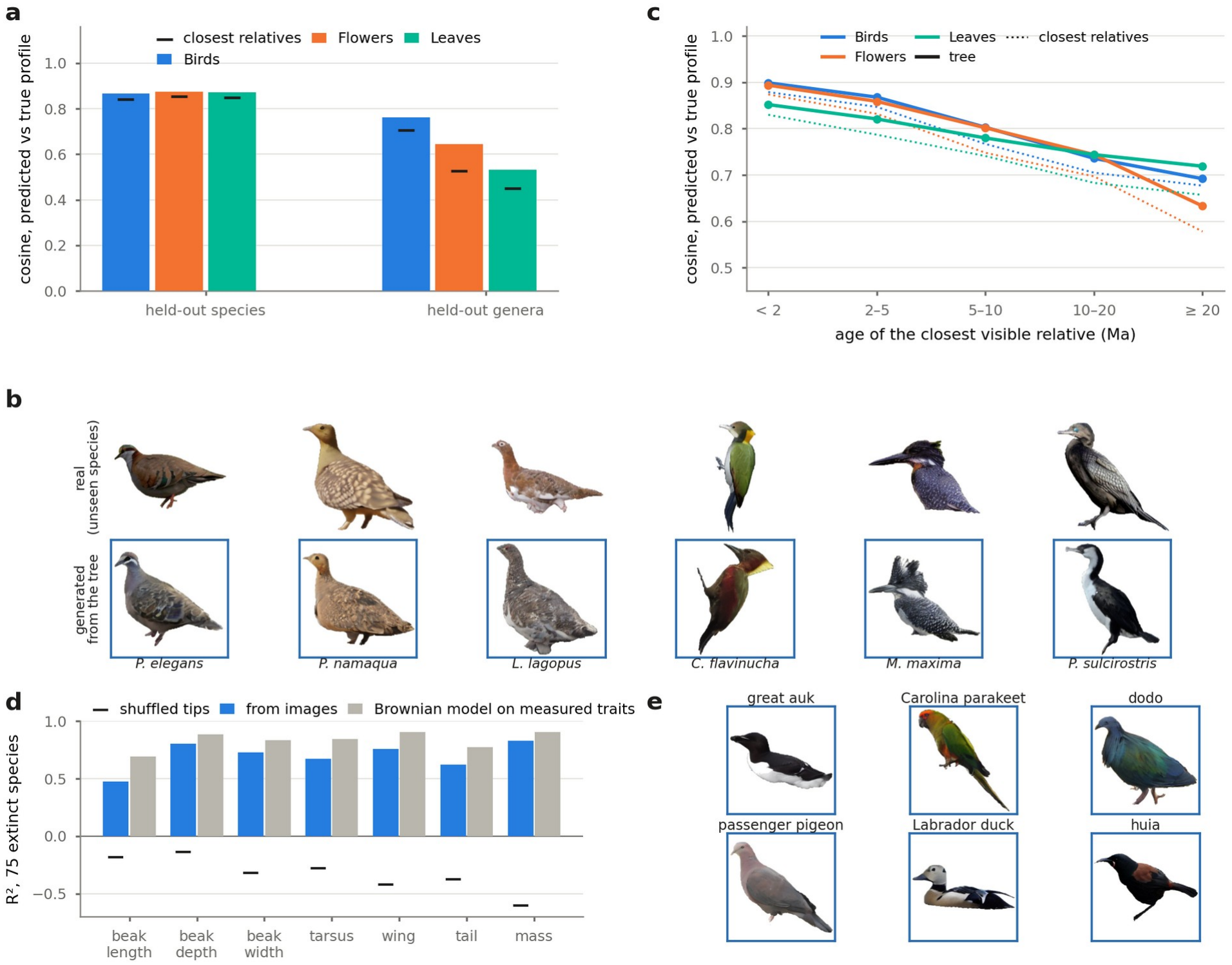
The tree predicts unseen and extinct species. a, Median cosine between predicted and true profiles for held-out species and genera: tree (bars) and closest relatives (dashes). b, Held-out birds: real image (top) and image generated from the predicted profile (bottom). c, Prediction against the age of the closest relative with images. d, R^2^ of museum measurements of 75 historically extinct birds (AVOTREX) predicted from images (blue), from measured traits (grey) and with shuffled tips (dashes). e, Extinct species generated at their place in the tree. Generated images: hold-out generator, which never saw the species tested; real images under CC0 or CC BY (**Supplementary Table S2**).

The same holds for birds lost in historical times, which no image shows. Placed in the tree by AVOTREX (Sayol et al. 2024), 75 extinct species get beak, wing, tail and tarsus measurements from their predicted profiles with R^2^ 0.48–0.80 and body mass with 0.83, nearly as well as a model run on measurements, the error growing with isolation (**Fig. 3d**). Their images are plausible birds of the right group: the great auk as a black-and-white auk close to the razorbill, the Carolina parakeet as a green parakeet with an orange head, the huia as a black bird with a chestnut saddle (**Fig. 3e**; **Supplementary Fig. S13**). A prediction carries only what relatives share, however: the dodo comes out as the Nicobar pigeon, because island gigantism arose on a single branch.

### 4. A single ratio tells how far ancestors can be trusted

We measured the reliability of every ancestor by one number, the ratio of its posterior spread to its distance from the average species. Below 1, what sets the ancestor apart exceeds its uncertainty and it can be drawn as a particular organism. In birds, ancestors younger than 2 million years stand 5.3 times their uncertainty away from the average bird, 1.9 times at 10–20 million years and less than once beyond 40 million years; plants reach this limit earlier, at about 13 million years for flowers and 20 for leaves (**Fig. 4a**). Over the 23,006 ancestors of the three trees, 97% of bird, 76% of flower and 75% of leaf ancestors stand out (88%, 25% and 41% of those older than 10 million years), and the history of a living species stays trustworthy for a median of 23 million years in birds, 8 in flowers and 11 in leaves (**Supplementary Figs S14, S15**). This limit is not a weakness of images: under Brownian motion, the uncertainty of a deep ancestor does not vanish however many species are added (Ané 2008).

**Figure 4.**
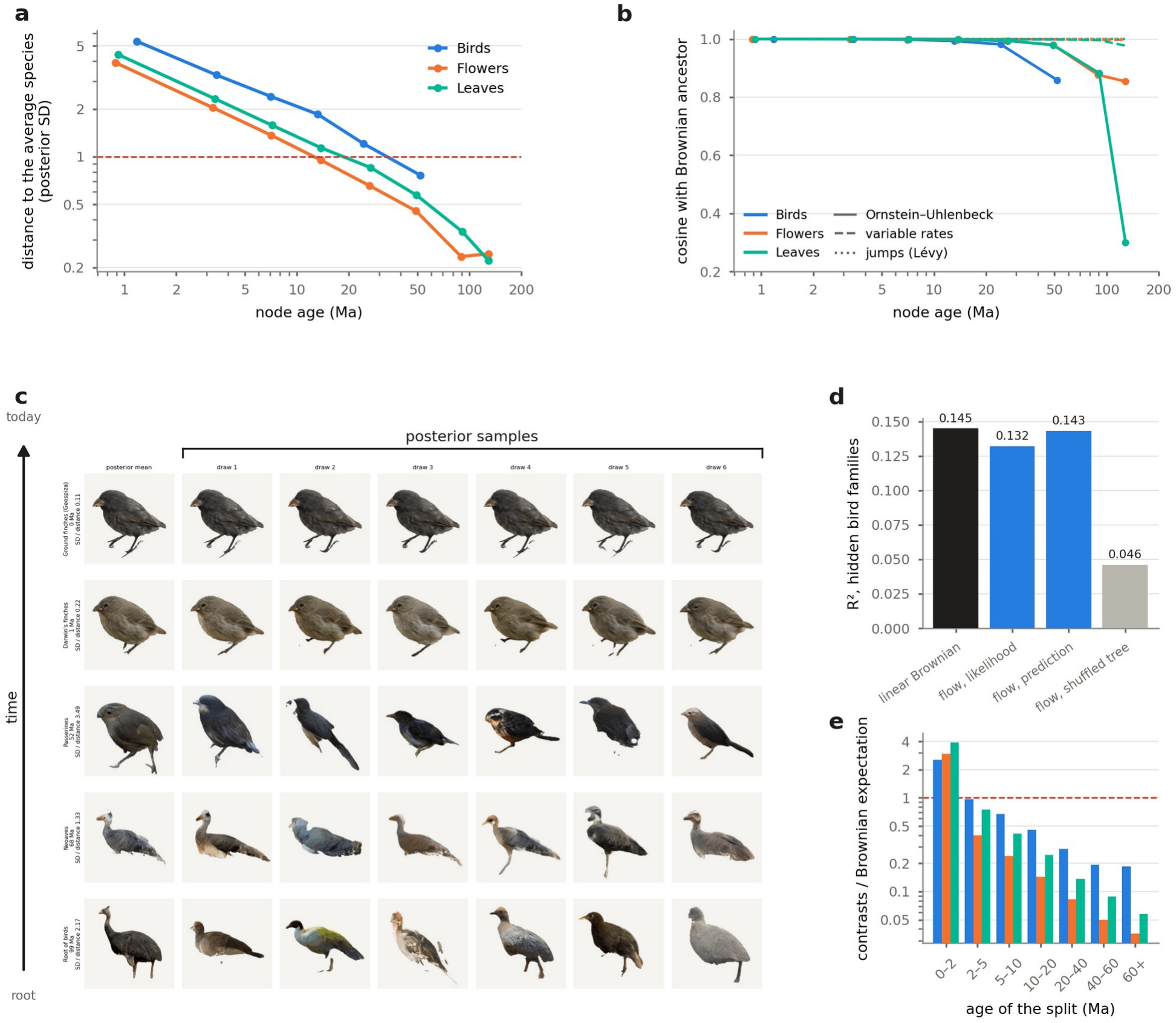
How far ancestors can be trusted. a, Distance of each ancestor from the average species, in posterior standard deviations, against node age; below 1 (dashed) it cannot be told apart from the average species. b, Agreement (cosine) between Brownian ancestors and those of three alternative models, by node age. c, Posterior fans at five bird nodes, from the ground finches (top) to the root of birds (bottom): posterior mean (left) and six draws, same noise and pose in a row. d, R^2^ on hidden bird families for linear Brownian reconstruction and for normalising flows trained on the tree, to predict, or on shuffled tips. e, Squared independent contrasts relative to their Brownian expectation (dashed), by age of the split. Birds blue, flowers orange, leaves green.

The ratio predicts the error of ancestors. In simulations with known ancestors on the same trees, in all 1,024 dimensions and under processes that the reconstruction ignores (trends, Ornstein–Uhlenbeck pulls, jumps, variable rates, extinction of half the species or of whole clades), ancestors with a ratio below 1 were closer to the true ancestor than the average species in 94–100% of cases, and the reconstruction was closer to the truth than the closest living descendant in 88–100% of nodes, with 0.49–0.71 times its error (**Supplementary Fig. S16**). The horizon itself is an order of magnitude rather than a measurement. Over 100 dated bird trees the ancestors barely move (median cosine 0.9999) and 96% still stand out (**Supplementary Fig. S17**). On held-out species, the 95% intervals are too narrow below 2 million years and too wide beyond about 10 in birds and 2 in plants; recalibrating them gives horizons of 18, 34 and 21 million years, but in simulations predicts the error of ancestors no better and makes plant ancestors overconfident, so we keep the original ratio (**Supplementary Table S5**; **Supplementary Table S6**). The real data lose distinct ancestors with age as Brownian motion does when part of each species’ appearance is its own (Pagel’s λ about 0.9), which prediction of held-out species slightly prefers (**Supplementary Fig. S16**c, d); under λ = 0.95 the ancestors keep their direction (cosine ≥ 0.98) and the horizon lengthens to 34–58 million years, but Brownian intervals stay right when λ is true whereas λ intervals are too narrow when it is not. A stricter threshold of 0.5 shortens the median horizon to 10 million years in birds and to zero in plants (**Supplementary Table S6**). The horizon is thus of the order of twenty million years in birds and ten in plants.

AncestralView shows this limit instead of hiding it: each ancestor is drawn with a fan of posterior draws rendered with the same noise and pose (**Fig. 4c**). The fan is closed for the ground finches (ratio 0.11) and Darwin’s finches (0.22), and open for Neoaves (1.33), the root (2.17) and passerines (3.49), whose crown rests on a single early split. The posterior has a single mode at the nodes tested, and on 258 flower species hidden from tree and generator the image of the posterior mean comes closer to the true species than the largest mode of the draws. The draws, however, carry discrete uncertainty that the mean hides: where a standard discrete model (Mk) is uncertain about flower colour or bird lifestyle, the share of draws in each state follows its probability, as at a Fabaceae node where the mean is yellow and the draws yellow, red or pink (**Supplementary Fig. S18**a–c). This is Felsenstein’s threshold model (Felsenstein 2012), with the profile as the hidden value: a linear probe on profiles gives threshold probabilities that agree with Mk at 89–98% of nodes (**Supplementary Fig. S18**d, e). The website therefore shows each ancestor as its posterior mean beside four draws.

No alternative model clearly predicts living species better. Eight alternatives to Brownian motion, from rates that vary by order or branch to rare jumps and pulls towards an optimum (Hansen 1997; Butler & King 2004), predict held-out species no better, Pagel’s λ gaining at most 0.012 in R^2^, and variable rates and jumps leave the ancestors in place (cosine ≥ 0.98; **Fig. 4b**; **Supplementary Fig. S19**; **Supplementary Table S7**). Only Ornstein–Uhlenbeck moves deep ancestors, but prediction prefers half-lives of 40 million years or more, fossil leaves reject a strong pull (**Result 5**), and even strong pulls keep the direction of every ancestor younger than 40 million years (**Supplementary Fig. S16**e). Sister species differ more than expected at young splits and less at old ones (**Fig. 4e**; **Supplementary Fig. S19**c), as expected when part of each species’ appearance is its own, but models that fit this better improve no prediction. A learned non-linear geometry in which evolution is Brownian (a normalising flow) predicts hidden families worse when fitted to the tree, ties with the linear model when trained to predict, and destroys the prediction on shuffled tips (**Fig. 4d**; **Supplementary Fig. S20**; **Supplementary Table S8**). Profiles from another unsupervised network (MAE; He et al. 2022) or from hand-made descriptors follow the tree too, with a weaker signal (**Supplementary Table S4**). The limit is information: living species hold no more about deep ancestors than linear Brownian reconstruction already extracts.

### 5. Fossils and measured traits sharpen deep ancestors

Living species share one blind spot, whatever the representation. Placed on the tree at their age, 28 dated fossil auks (Smith 2016) get a body mass from images as good as from measured masses, but both underestimate it by a factor of about 2, and 7 for the flightless giants: auks became smaller over time, a trend no model of living species can see. Fossils inside the reconstruction remove much of this error: with 74 dated fossils of known mass entered as tips that carry mass only, from auks and penguins to Presbyornis, Lithornis and terror birds (Smith 2016; Ksepka et al. 2020, 2023), the error on a held-out fossil drops from a factor of about 6 to 2 (**Fig. 5a**). Images move only where mass matters to appearance: the common ancestor of penguins and tubenoses becomes a darker, heavier bird (**Fig. 5b**), whose mass of up to 24 kg, driven by fossil penguins and spread back by a single rate, is an upper bound rather than an estimate. Measurements of the kind fossils provide also help where the tree is blind: given only the eight body measurements of hidden bird families, the explained variation rises by a third (R^2^ 0.145 to 0.196), most when the closest visible relative split less than 20 million years ago and not at all beyond 60 (**Fig. 5c**).

**Figure 5.**
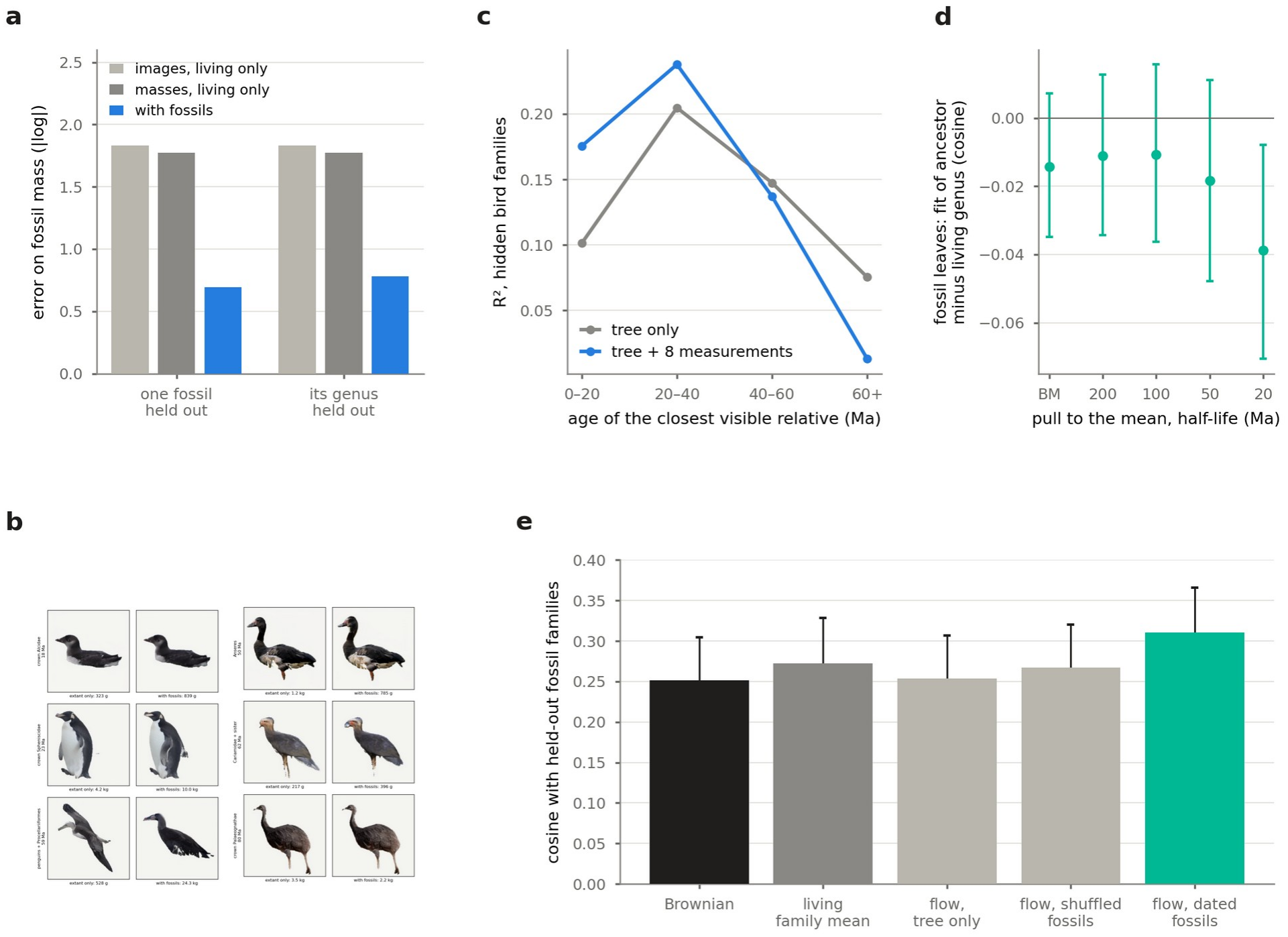
Fossils and measured traits sharpen ancestors. a, Error on the body mass of 74 dated bird fossils, each held out alone or with its genus, from images of living species, from living masses, and from the joint model of profile and mass that includes the other fossils. b, Ancestors without (left) and with (right) the dated fossil masses; only the penguin–tubenose ancestor changes visibly. c, Pseudo-fossils: R^2^ on hidden bird families with the tree only and with eight measurements of each hidden species, against the age of the closest visible relative. d, Fit of 266 fossil leaves to the reconstructed ancestor minus the living genus, under Brownian motion and increasing Ornstein–Uhlenbeck pulls. e, Prediction of held-out fossil leaf families by Brownian motion, the living family and normalising flows (95% intervals).

In plants, 266 fossil leaves of 20 genera (Wilf et al. 2021) placed at their age are about as close to the reconstructed state of their lineage as to the mean of their living genus, and a strong pull towards the mean, the only model that moves deep ancestors, fits them worse (**Fig. 5d**). A non-linear geometry trained with 2,830 dated fossil leaves predicts held-out fossil families better than Brownian motion (cosine 0.311 against 0.252), whereas trained on the tree alone it gains nothing (**Fig. 5e**), although it can overshoot where a lineage is nearly empty today. Fossils thus carry the information that living species lack.

### 6. Case studies: what ancestral images can and cannot tell

The ancestor of Darwin’s finches had a small, pointed beak. One could expect it to lie half-way between the small- and large-beaked living finches; reconstructed from images alone, it instead sits on the small-beak side, closest to the small tree finch and the warbler finches, with a beak 5.1 mm deep against 7.9 mm for living finches on average, even when all finches are hidden (**Fig. 6a**; **Supplementary Fig. S21**). The genes are consistent with this: the share of the blunt ALX1 haplotype orders living finches along the same image axis (ρ = 0.70; P = 0.015 with the tree), and its reconstructed frequency at the ancestor is 0.04, the pointed form that the outgroup shows to be ancestral (Lamichhaney et al. 2015), as do seven further beak and body-size regions (Lamichhaney et al. 2016; **Supplementary Fig. S21**b). Because the blunt haplotype is common in only three ground finches and genes and images are read on the same tree, which ignores gene flow, this is consistency rather than an independent test.

**Figure 6.**
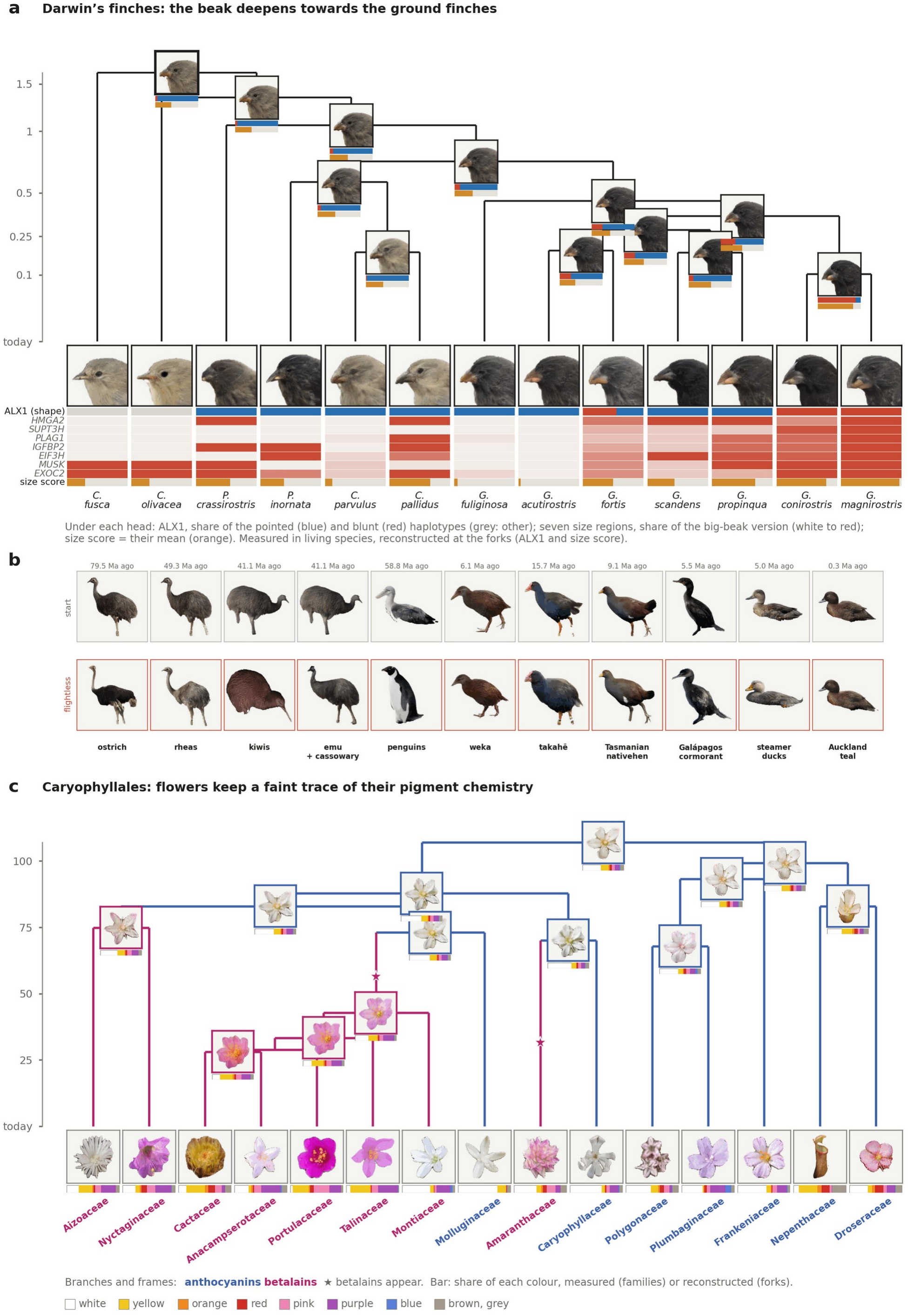
What ancestral images can and cannot tell. a, Darwin’s finches: generated head of each living finch and of the ancestor at each fork, with ALX1 haplotypes (pointed blue, blunt red) and a size score from seven genomic regions, measured in living species and reconstructed at the forks. b, Losses of flight: ancestor at the start of the branch (top) and flightless species (bottom, red frames). c, Caryophyllales: one species per family and ancestors at the forks, with the share of each flower colour; branches coloured by pigment (betalain pink, anthocyanin blue). Same noise within each panel.

The same reconstruction reaches other characters. The male–female difference of a hidden species, predicted along the tree, tells the male from the female in 95% of 519 species (P = 2 × 10^−19^), so that ancestors can be drawn as both sexes, such as brown females and black males for Darwin’s finches (**Supplementary Fig. S22**); observers, however, mark the sex mostly where the sexes differ. In seven flightless lineages outside the ratites, the relative wing length read from images shortens on the branch where flight was lost (P < 0.0001), although birds in flight were excluded (**Fig. 6b**); in ratites, whose losses were repeated (Sackton et al. 2019), the method fails instructively and gives their common ancestors a flightless look. In Caryophyllales, families that replaced anthocyanins by betalains (Sheehan et al. 2020) are predicted from their flower profiles in 81% of cases (P = 0.005), and the reconstructed flower moves towards the betalain palette on the branches where they appear, the cactus ancestor going from half white to one fifth white (**Fig. 6c**): a discrete character followed by a continuous model, although its few changes allow only a weak test (P = 0.04–0.06).

### Discussion

Whole-organism appearance, measured without coding a single character, behaves as a trait across the tree of life: it follows the genetic tree, predicts unseen species and still singles out convergences such as mimicry that measurements miss. Its reconstruction gives every branch of large trees a change in appearance, with its uncertainty, that can be drawn and that dates changes the tips cannot place: the pointed beak of the first Darwin’s finch, consistent with ALX1, the wings that shrink where flight was lost, the lineage on which a mimic came to resemble its model, the differences between males and females, the colours of betalain flowers.

The ancestral images are hypotheses with a measured reliability, not portraits. Ancestors younger than about 20 million years in birds and about 10 in plants (**Supplementary Table S6**) are pinned down by their descendants and hardly depend on the model of evolution or the geometry of the space. Older ones drift towards the average of what survived, because living species carry a bounded amount of information about them, and only information from the past moves them: dated fossil masses cut the error on held-out fossils threefold and redraw the ancestors of penguins. Posterior fans make this horizon visible and turn the images into predictions that new fossils can test, such as the look of stem penguins or of the first Darwin’s finch.

Ancestral states also give comparative genomics the phenotype it lacks. Genomes are compared branch by branch (Hiller et al. 2012; Sackton et al. 2019), but the phenotype is still coded by hand, mostly as a binary trait, because only the tips are observed. The reconstruction provides, for every branch, a change in all directions of appearance at once, placed on that branch and drawable, so that a genomic signal can be asked which aspect of appearance it goes with and the answer checked by eye. With genomes covering much of bird diversity (Feng et al. 2020), and most species lying on branches younger than the horizon, such a screen is within reach.

Limits remain. Every species tested is a survivor, so selection on appearance would bias ancestors in a way no test on living species can detect; DINOv3 does not see absolute size; traits lost repeatedly in neighbouring lineages are reconstructed as lost once and too early; iNaturalist favours common, visible species, perched birds, open flowers and males; and dated trees are uncertain at their base, with topological uncertainty outside our intervals. The approach will improve with its ingredients: denser trees, better vision models and generators, standard images of every species from several views and with a scale, and more fossils placed in the tree with generators trained to draw them. The same pipeline applies to any clade with images and a tree, from insects to fungi.

Every living species carries a trace of those that came before it: read together along the tree, the images people share every day bring back into view forms that no one has seen for millions of years.

## Data and code availability

The repository github.com/biocompibens/ancestral-view holds what is needed to render any species, ancestor or film again, at any frame rate and along any path of the trees: the dated genetic trees of the analyses and the final trees of the website, the DINOv3 profile of every species, the posterior mean and four posterior draws of every ancestor, the noise seed and reference pose of each set, the lists of held-out species, the weights of the two generators after 900,000 steps (held-out species excluded) and 1,000,000 steps (all species; release generators-1M, with the Stable Diffusion 2.1 autoencoder under its CreativeML Open RAIL++-M licence), and command-line tools that render any node or a film between any two nodes. The following will be archived on Zenodo (DOI at acceptance): the list of the iNaturalist observations used (observation, photo, licence and harvest decision), the per-image DINOv3 features and image codes (VAE latents) of every kept crop, and the code of the harvest, of the training of the generators and of every analysis and figure. Images are not redistributed: they remain on iNaturalist under their original licences, and the identifier and licence of every image used are listed in this release. About 77% of the training images carry a CC BY-NC licence, 13% CC BY, 3% CC0, 3% CC BY-SA and about 5% a no-derivatives licence; the generator weights are therefore released for non-commercial use only. Real images shown in the figures are under CC0 or CC BY licences; their authors are credited in **Supplementary Table S2**.

## Use of AI tools

Every generated image comes from the generators trained in this study and is shown inside a frame, in the figures and on the website, whether it depicts an ancestor or a living species; an image without a frame is always a real iNaturalist image. Claude code (Anthropic), an AI assistant, helped to write the code for the analyses, figures and website and to revise the text, under the direction of the author, who checked the analyses and takes full responsibility for the content.

## Acknowledgements

I thank the IBENS computing service for their support in server maintenance, and the iNaturalist observers and identifiers whose images and identifications made this work possible.

