## Supplementary information for "Seeing ancestral birds and plants"

Contents


1. **Materials and Methods**
2. **Supplementary Text**
3. **Supplementary Figures S1–S22**
4. **Supplementary Tables S1–S8**


#### Materials and Methods

**Images and profiles.** iNaturalist open data under Creative Commons licences, at most 1,500 images per species. Grounding DINO (Liu et al. 2024) detects the object (one bird; a single flower or a leaf), SAM 2.1 (Ravi et al. 2025) cuts it out without manual repair and Qwen2.5-VL (Bai et al. 2025) checks it; blurred, cut-off, fragmented, captive and duplicate objects are removed, and birds cut by an object in front of them are excluded from the profiles. Each object is framed in a square 20% larger than its longest side, at 256 pixels, on a white background. No image is stored: only its DINOv3 vector and its Stable Diffusion 2.1 latent (Rombach et al. 2022; $4 \times 32 \times 32$ numbers), from which the object can be drawn again. The DINOv3 vector is the class token of ViT-L/16 (1,024 dimensions), averaged with the mirror image. A species profile is the mean vector over its crops after removing the 10% furthest from the geometric median, separately per plant organ; its sampling error, $\mathrm{tr}\,\Sigma / n$, enters every model as measurement error. With 20 images, profiles match those from all images (distance matrices correlated at 0.95–0.97), which sets the threshold of all analyses (see Reliability test of profiles, below; **Supplementary Fig. S6**).

**Trees and species sets.** Birds: Aves 1.7 (McTavish et al. 2025), keeping only species placed by at least one primary molecular study (9,301 species). Plants: GBOTB restricted to sequence-placed species (Smith & Brown 2018); the leaf set also includes non-flowering seed plants, such as the conifer Nageia nagi. Names are matched exactly. Each set has one analysis tree, pruned to its species with at least 20 images: 6,189 bird, 9,849 flower and 6,971 leaf species (3,486 species in both plant sets; 19,523 distinct species in all; **Supplementary Table S1**); these trees are used for every measurement. Held-out species (birds: 298 species plus 10 whole genera; plants: 500 species plus 20 whole genera; on the analysis trees, 303 bird, 258 flower and 159 leaf species) are never used to train a generator, build an ancestor or predict another species, so that ancestors are reconstructed from 5,886 bird, 9,591 flower and 6,812 leaf species. The website uses larger trees that also place species from taxonomy; they are never used in a measurement (see Species of the website and of the generators, below).

**Ancestral reconstruction and prediction.** Ancestral states are conditional expectations of a multivariate Gaussian process (Brownian motion) on the dated tree, with the generalised least-squares root and the measurement error of each species; their uncertainty is the conditional variance. A hidden species is predicted at the point where its branch joins the tree and scored by the cosine between predicted and true profile (both centred on the training mean), pooled $R^2$ and the rank of the true species, against profiles shuffled across tips. Alternative models: Pagel’s $\lambda$ and $\delta$ (Pagel 1999), Ornstein–Uhlenbeck (Hansen 1997; Butler & King 2004), rates per order (O’Meara et al. 2006), penalised multivariate Brownian motion (mvMORPH; Clavel et al. 2019), variable rates per branch (Venditti et al. 2011; Castiglione et al. 2018), Lévy jumps (Landis et al. 2013; Landis & Schraiber 2017) and persistent direction; agreement between models and the distance of each ancestor from the average species, in posterior standard deviations, are computed at every internal node (**Fig. 4a, b**). Standardised independent contrasts (Felsenstein 1985), with the measurement error of each species added to its terminal branch, were divided by their expectation under the fitted Brownian rate and binned by the age of the split (**Fig. 4e**; **Supplementary Fig. S19c**). Tree uncertainty (birds): the same reconstruction on each of the 100 dated trees of Aves 1.7, pruned to the same species; each node of the analysis tree is followed by the common ancestor of its species, and the total variance is the mean posterior variance plus the variance of the ancestral state across trees (**Supplementary Fig. S17**).

**Uncertainty and calibration.** The average species is the generalised least-squares estimate of the root. The ratio of an ancestor is its posterior spread, summed over all dimensions, divided by its distance from the average species; the horizon of a lineage is the age of its last ancestor, going back along it, whose ratio stays below 1 (0.5 for the stricter version). Coverage was measured on held-out species (5 random folds, 5 folds of whole families with the seeds of the main analysis, and the test species), each predicted with variance $s^2 c_i R + E_i$ ($c_i$, conditional variance of the tree including the uncertainty of the root; $R$, covariance of the standardised contrasts of the training fold; $E_i$, measurement error). Residuals were projected on the 20 leading axes of $R$; coverage per axis is the share of $|z| < 1.96$, joint coverage the share of $\Sigma z^2$ below the 95% quantile of $\chi^2$ with 20 degrees of freedom, and the mean of $z^2$ is 1 for calibrated intervals. For the recalibrated ratios and horizons (**Supplementary Table S6**), $\log z^2$ was regressed on $\log c_i$ over held-out species, and the posterior standard deviation of each node was multiplied by the square root of the factor predicted from its own posterior variance. Evolution simulated with known ancestors is described below (Simulated evolution with known ancestors; **Supplementary Fig. S16**; **Supplementary Table S5**).

**Posterior draws and discrete characters.** Posterior draws are the posterior mean plus the square root of the conditional variance times standard normal vectors along the evolutionary covariance $R$, estimated from standardised independent contrasts; each draw is generated and can be re-encoded by DINOv3 with the harvest preprocessing. Their modes were tested by Gaussian mixtures with a parametric bootstrap (see Number of modes, below). Flower colour (from image pixels) and bird lifestyle (AVONET) were reconstructed with a two-rate Mk model (Pagel 1994); generated draws were scored with the same pixel classes or a linear probe on profiles (see Mk reconstructions of colour and lifestyle, below). Threshold probabilities come from the Brownian posterior of a linear probe score (see Threshold model, below; **Supplementary Fig. S18**).

**Generators.** Latent diffusion transformers (DiT-L/2; Peebles & Xie 2023, about 460 million parameters each), one for birds and one for plants, trained from scratch by flow matching (Lipman et al. 2023) on the latents of the 256-pixel crops, each image conditioned only on its own DINOv3 vector and on the measured orientation of the object (pose and facing direction for birds, main-axis direction for flowers and leaves). No species label, species profile, ancestor or tree enters training: a species profile or an ancestor given at generation is a point on which the generator was never trained. Batch 256, learning rate $10^{-4}$ after 5,000 warm-up steps; images are generated in 50 steps with an exponential moving average of the weights (decay 0.9999). Each generator was trained without the held-out species up to step 900,000 (hold-out generator), then with every species up to step 1,000,000 (all-species generator; see Training sets of the generators, below). Every test on held-out species and every figure uses the hold-out generator at step 900,000 (the all-species generator appears only as a comparison in **Supplementary Fig. S8**); the website uses the all-species generator. Ancestral states are estimated on the profiles only; generated images are measured only to test the generator and the posterior draws.

**Image quality and recognition.** Image quality was judged without DINOv3, against real crops from other iNaturalist images, by Fréchet distances, precision and recall, a classifier that tells generated from real crops and an encoder trained without labels (see Fréchet distances, precision, recall and judges, below; **Supplementary Table S3**). For recognition by DINOv3, images of the 303 held-out bird species were generated (white background, reference pose) from the profile predicted by the tree (four noises), from the mean of the closest relatives (two noises) and from the true profile (two noises), and re-encoded by DINOv3 as in the harvest; four real images per species were encoded alike. Each vector was ranked against the profiles of all 6,189 species of the analysis tree by Euclidean distance; an image is recognised when its true species comes first, or among the first five (**Results 1 and 3**).

**Taxonomy, convergence and body measurements.** For each species with at least 50 images (5,433 birds, 8,667 flowers, 5,824 leaves), the nearest species is the one whose profile is closest (Euclidean distance corrected for sampling error); chance is the share of the other species that belong to the same genus, family or order (**Fig. 2c**). Among the 5,886 training bird species, the 70 (1.2%) whose nearest species belongs to another order form convergent pairs; their AVONET primary lifestyle and trophic niche (Tobias et al. 2022) were compared with those of random pairs of species from different orders (**Fig. 2e**). For the 5,062 bird species with AVONET measurements (187 families), a ridge regression (penalty chosen by internal validation) maps standardised profiles to each log-transformed measurement (body mass, wing, beak length, depth and width, tarsus, tail, hand-wing index) and to five ratios between them, cross-validated over 5 folds of whole families, so that the family of a predicted species is never seen in training; control: measurements shuffled across species ($R^2 \leq 0$; **Fig. 2d**). The same regression, trained without the species predicted, turns profiles into measurements for fossils, extinct birds and Darwin’s finches.

**Mimicry.** Mimic–model pairs were taken from the literature (Willis 1963; Diamond 1982; Payne 2005; Davies & Welbergen 2008; Prum & Samuelson 2012; Prum 2014): 17 established and 7 proposed, all placed in Aves 1.7 by molecular data. Because several mimics have fewer than 20 images, distances were measured on profiles of perched birds from species with at least five such images (6,178 species; nothing is predicted, so held-out species are included). For each pair, the Euclidean distance between the two profiles was ranked among all pairs of species whose split lies within ±15% of that of the pair (at most 300,000 random pairs), giving a percentile; the same was done with eight AVONET measurements (log-transformed and standardised), with MAE and with 116 hand-made descriptors (see MAE and hand-made descriptors, below). Specificity is the share of congeners of the mimic, not themselves listed as mimics, that lie further from the model than the mimic. Blind scan: all pairs that split more than 30 million years ago were ranked within 40 age classes of equal size, and each species was scored by its smallest percentile; brood parasites (obligate parasitic cuckoos, honeyguides, Vidua, Anomalospiza, Molothrus, Heteronetta) were compared with non-parasitic cuckoos (one-sided Mann–Whitney test, 9,999 permutations of the labels) and with all other birds. For dating, the ancestors on the lineage of the mimic, up to its common ancestor with the model, were reconstructed from training species and their distance to the profile of the model compared with that of the mimic.

**Fossils.** Fossils are dated tips, attached on the branch of their clade at their age, between the crown node and the parent node. The 74 bird fossils carry body mass only: 28 Pan-Alcidae (Smith 2016), 38 penguins whose mass was estimated from the humerus (Ksepka et al. 2023, Table 3) and eight other fossils, among them Presbyornis, Lithornis, four phorusrhacids and Pezophaps (Ksepka et al. 2020, Data S1); ages come from the Paleobiology Database or the original publications. Masses were predicted with each fossil, then each fossil genus, held out: from images, the reconstructed profile at the point of the fossil turned into log mass by the ridge regression above (no fossil used); from masses, Brownian motion on the log mass of living species; jointly, the reconstructed profile corrected by the masses of the other fossils through the evolutionary covariance between profile and log mass, in a joint Brownian model (**Fig. 5a**). Fossil leaves are cut out with the harvest pipeline and compared after centring. Pseudo-fossils: whole bird families hidden, with eight AVONET measurements kept, in a joint Brownian model of profile and traits. Extinct birds: AVOTREX (Sayol et al. 2024) grafting rules on BirdTree (Jetz et al. 2012), profile translated into traits by ridge regression.

**Darwin’s finches.** Thirteen finch species have a profile. The beak depth of a node is given by the ridge regression above, trained on all birds except Darwin’s finches, applied to its reconstructed profile; with all finches hidden, the ancestor is predicted from non-finch species only. The image beak axis runs from the profile of the small ground finch (0) to that of the large ground finch (1). The share of the blunt ALX1 haplotype (Lamichhaney et al. 2015, read from their Fig. 3c) and the frequency of the large allele at the most associated SNP of seven body-size regions (Lamichhaney et al. 2016, read from the colour bins of their Fig. S2A) were averaged over the populations of each species, compared with the image axis by

Spearman $\rho$ and by generalised least squares under Brownian motion on the finch tree, and reconstructed at the finch nodes by Brownian motion on the same tree (**Supplementary Fig. S21**).

**Statistics, website and other analyses.** Distances between profiles are corrected for sampling bias. Mantel tests use 199 permutations and multivariate K (Adams 2014) 999 permutations of the tips; 95% intervals come from bootstraps over families or genera. The AncestralView website (https://biocompibens.github.io/ancestral-view-site/) shows the reconstructions; it was computed in advance and computes nothing (see Website construction and films, below). Further analyses are each described once below: reliability of profiles, number of modes, Mk reconstructions, threshold model, male and female ancestors, normalising flows, losses of flight, flower pigments, other encoders, simulated evolution, image quality and half-way images.

### Supplementary Text

**Reliability test of profiles.** For 500 well-imaged species per set (birds with at least 150 images, flowers and leaves 200), half of the images form a reference profile (median 80 images for birds, 127 for flowers, 123 for leaves) and n images drawn from the other half a test profile (**Supplementary Fig. S6**). With 20 images, the error of the test profile is about half the distance from the species to its nearest neighbour, matches sampling theory within 3–4%, and matrices of distances between species correlate at 0.95–0.97 with those built from all images.

**Species of the website and of the generators.** The analyses and the AncestralView website do not show the same species, because they serve different aims. Both keep only species with at least 20 images. The analyses keep only species placed by genetic data, so that comparing images with the tree is not circular, and set species aside to test predictions; they use the hold-out generator. The website aims to show as much of the tree of life as possible: it uses the all-species generator, adds the held-out species and places on the tree, from taxonomy, species that have 20 images but no genetic data; these additions are marked on the website. Its trees start from the complete trees, the Aves 1.7 summary tree (McTavish et al. 2025) and ALLOTB (Smith & Brown 2018): they hold 6,680 bird species (612 placed from taxonomy), 15,562 flower species (5,713) and 9,754 leaf species (2,783) with at least 20 images (**Supplementary Table S1**). The generators learn from every kept image of every harvested species (6,922 bird and 37,486 plant species), many more than are placed on the trees. Plant objects other than single flowers and leaves (inflorescences, rosettes and fruits; 5.0 million crops of 37,303 species) vary too much in size and kind to be compared across species: they are not analysed, but they were used to train the plant generator.

**Number of modes.** Posterior draws of a node or a hidden species (see Posterior draws and discrete characters, above) were generated (flowers: hold-out generator, step 900,000; birds: step 900,000; white background, 50 steps, 256 px) and re-encoded by DINOv3 with the harvest preprocessing (bicubic 224 px, class token averaged with the mirror image). Three arms: draws with varied noise (draw k with noise k); a control of 64 noises at the posterior mean (generator noise alone); the same draws with one fixed noise (posterior alone). Mixtures of one to three full-covariance Gaussians were fitted on the projection onto the three leading axes of R, fixed in advance; a principal component analysis fitted on the same 64 points in 1,024 dimensions gives non-Gaussian scores and spurious modes. The number of components was chosen by a parametric bootstrap of the likelihood ratio (99 simulated sets under the smaller model, $p < 0.05$), not by BIC; on 40 sets of pure Gaussian draws it retained one component 39 times. Colour: mean CIELAB of the object pixels, with the same mixture test in three dimensions. Truth test: for each of the 258 hidden flower species (at least 20 images), 48 draws, 16 noises at the posterior mean and 16 noises at the true profile; the target is the mean DINOv3 vector of the images generated from the true profile; predictions are the mean vector of the images generated from the posterior mean, of all draws, and of the draws in the largest component; scores are the cosine distance to the target, the rank of the true species among all targets, and the colour difference $\Delta E$ (CIE76), compared by Wilcoxon signed-rank tests.

**Mk reconstructions of colour and lifestyle.** Flower colour was measured on up to 12 real images per species (decoded white-background latents, mask eroded by 3 pixels, green and very dark pixels removed), as the share of the coloured surface in eight CIELAB hue and chroma classes; binary traits: yellow (yellow and orange > 50%), white (> 50%), pink to purple (red, pink and purple > 50%), blue (> 30%). Bird traits: AVONET Primary.Lifestyle (aquatic, aerial). Each binary trait was reconstructed on the analysis tree with an Mk model with two rates (Pagel 1994) fitted by maximum likelihood, the root at the stationary distribution, and marginal probabilities from a downward and an upward pass. Nodes (at least 8 species, at least 3 scored species per daughter) were chosen from Mk alone: three confident nodes per trait (probability $\geq 0.95$, both daughters $\geq 80\%$ in that state) and up to six nodes whose daughters are $\geq 80\%$ in opposite states, without nested nodes. At each node, 64 posterior draws, 64 noises at the posterior mean and 4 noises for each of up to 20 species per daughter were generated (hold-out generators, step 900,000). Generated colour was scored with the same pixel classes; generated lifestyle with an L2 logistic regression on standardised species profiles (inverse regularisation 0.05, balanced classes), applied to the DINOv3 vector of each generated image.

**Threshold model.** For each binary trait, an L2 logistic regression (inverse regularisation 0.05, balanced classes) on standardised species profiles gives a linear score $L = w \cdot z + b$. At each node, the Brownian posterior of the profile (posterior mean, covariance $v \cdot R$ with $R$ the covariance of standardised contrasts, as for the posterior draws) gives $L \sim N(\mu, \sigma^2)$, hence a threshold probability $\Phi(\mu/\sigma)$. It was compared with the Mk marginal probability at all nodes of at least eight species, and with the share of generated images in the state at the 54 nodes of **Supplementary Fig. S18**.

**Male and female ancestors.** Sex annotations of iNaturalist observations were matched to the bird images (33,432 images of males, 16,194 of females). For each species with at least three images of each sex (919 species), $d$ is the mean male profile minus the mean female profile. The $d$ of a hidden species, or of a node, is the Brownian expectation from the $d$ of the other such species on the analysis tree (root by generalised least squares), with weights recomputed on this subset. Test: the 519 species with at least five images of each sex, each hidden in turn (21 of them test species); scores: cosine and Euclidean distance between predicted and true $d$, against the mean $d$ of all species and against $d = 0$ (Wilcoxon signed-rank test); attribution: the predicted male (true species mean $+\ d/2$) is closer to the true male mean than to the true female mean. Ancestors: male $= \mu + d/2$, female $= \mu - d/2$, rendered with the hold-out bird generator and the same noise for the three images. Control: with the sexes shuffled within each species (200 times), the true dimorphism exceeds the 95th percentile of the null in 86% of the 519 species. We also asked whether the tree predicts the spread of images around a species mean (pose, light, setting): taking that spread from the relatives of a hidden species barely beats taking it from random species (energy distance to the true images, around the true mean, 0.323 against 0.329; 303 test species), and around a predicted mean the error on the mean dominates.

**Normalising flows.** A normalising flow (four affine coupling layers with fixed random rotations, initialised at the identity) maps the 64 leading principal components to a space $z$ in which ancestors are reconstructed under Brownian motion with Pagel’s $\delta$ and a nugget; the remaining dimensions stay linear, and $z$ is mapped back exactly. Losses: (i) Brownian log-likelihood of the tree plus the log-determinant of the Jacobian; (ii) prediction of random hidden clades (3–300 species) or 5% of species, as conditional likelihood or as squared error in the DINOv3 space; (iii) for leaves, (ii) plus the error on dated fossil leaves of training families. Early stopping on validation families inside the training set; evaluation on whole families held out (5 folds), with a flow trained on a tree with shuffled tips as control.

**Losses of flight.** Eleven flightless lineages placed by molecular data were studied (ostrich, rheas, kiwis, emu and cassowary, penguins, weka, takahē, Tasmanian nativehen, Galápagos cormorant, steamer ducks, Auckland teal), on the analysis tree of birds with profiles computed without images of birds in flight (5,768 species; flightless species kept from 10 images). For each lineage, the change $\Delta$ is the Brownian state at the flightless tip, or at the crown of the flightless group, minus the reconstructed state at the start of its branch. Relative wing length (residual of log wing length on log body mass among flying species; AVONET, Tobias et al. 2022) was read from profiles by a ridge regression trained on flying species only (penalty chosen by 5-fold cross-validation over families; $R^2$ 0.79 on hidden families) and applied to $\Delta$, in standard deviations among birds. Controls are branches of flying lineages whose length lies within a factor of 2 of that of the flightless branch; P is the share of 5,000 draws of one control per lineage whose mean change is as low as observed (seven non-ratite lineages: −0.85 standard deviations, $P < 0.0001$; four ratite lineages: −0.14, $P = 0.18$). Whether lineages change in the same direction was tested by the mean cosine between their $\Delta$, against multivariate Brownian motion simulated on the same tree with the same evolutionary covariance and against control branches, with and without the component along log mass, and with one lineage removed at a time. Regulatory elements accelerated in ratites were taken from Sackton et al. (2019).

**Flower pigments in Caryophyllales.** The pigment of each family (betalain or anthocyanin; 29 families) comes from Sheehan et al. (2020). Flower colour was measured on up to 60 real crops of single flowers per species (white-background latents decoded, mask eroded by 3 pixels, CIELAB under D65, green pixels (hue 105–190°, chroma ≥ 12) and very dark pixels ($L < 20$) removed) as the share of the coloured surface in eight classes (white, yellow, orange, red, pink, purple, blue, brown–grey); 764 species with at least 10 images. Pigment was predicted from the 40 leading principal components of the flower profiles, from colour, or from both, by a ridge logistic regression in which classes and families weigh equally, with each family, or each large clade, held out in turn; balanced accuracy was compared with pigments simulated on the tree under the fitted Mk model (at least two clades in each state) and with permutations of the clades (profiles, family held out: 81%, $P = 0.005$). Ancestors: pigment by a two-state Mk model with the root in the anthocyanin state, as in the outgroups (five gains of betalains, no loss), profiles and colours by the Brownian model; the change in colour and in profile on the branches where betalains appear was compared with 112 control branches.

**MAE and hand-made descriptors.** For each species of the analysis trees with at least 20 images, up to 16 crops were decoded from their stored VAE latents on a white background and encoded by MAE ViT-L/16 (timm vit_large_patch16_224.mae, self-supervised on ImageNet-1k without labels; mean of the patch tokens) and by 116 hand-made descriptors (Lab colour of the object: mean, standard deviation and $4 \times 4 \times 4$ histogram; area, elongation of the box, solidity, seven Hu moments in log and a radial profile over 36 directions scaled by the square root of the area; standardised). DINOv3 profiles were recomputed on the same crops. In each space, species means were reduced to 128 principal components; multivariate K (Adams 2014) was tested against 999 permutations of the tips, and distances between species were correlated with those of DINOv3 over 3,000 random species. Held-out species (5 random folds, and 5 folds of whole families, with the seeds of the main analysis) were predicted by Brownian reconstruction and by the mean of their closest visible relatives, and scored by the cosine with the true profile, both centred on the training mean; 95% intervals by bootstrap over species.

**Simulated evolution with known ancestors.** On each analysis tree, profiles were simulated in the 1,024 dimensions from the root down every branch, with evolutionary covariance $s^2\Sigma$ ($\Sigma$, the generalised least-squares covariance of the real profiles scaled to trace D; $s^2$, the fitted rate), and the measurement error $E_i$ of each real species was added at the tips. Processes: Brownian motion; Brownian motion with a constant drift along the leading axis of $\Sigma$ that moves the tips by two standard deviations of that axis over the height of the tree; Ornstein–Uhlenbeck processes started at their optimum, with half-lives of 2.5, 5, 10 and 20 million years and the half-life of the main analysis (40 million years in birds, the value chosen for each plant set); the 5-million-year process with the same drift added, or followed by extinction; rare jumps (Lévy process, half of the variance in jumps on about 5% of branches); rates multiplied on every branch by a log-normal factor ($\sigma = 1$); and, before the reconstruction, the extinction of 50% of the species at random or of whole clades (clades of 3 species to 2% of the tree, removed until 30% of the species are gone). Two replicates per process; one replicate of Brownian motion with Pagel’s $\lambda = 0.9$ (shared paths scaled by $\lambda$, the rest of the variance of each tip added independently at the tip). Ancestors were reconstructed exactly as for the real data (Brownian model, rate refitted on the simulated tips) and compared with the simulated state of each node, both centred on the mean of the tips used. An ancestor counts as closer to the truth than the average species when its distance to the true state is smaller than that of the average species; the cosine is taken between the reconstructed and the true change from the average species. Nodes with no species left below them were not scored. Model choice: for the real tips and for tips simulated under Brownian motion, Ornstein–Uhlenbeck processes of 10 and 20 million years and $\lambda = 0.9$, held-out species were predicted by exact leave-one-out under Brownian motion, Ornstein–Uhlenbeck processes (stationary covariance, half-lives of 5 to 160 million years) and Pagel’s $\lambda$ (0.8 to 0.95), each with its rate refitted and the measurement error of each species. Recalibration on ancestors: the recalibration fitted on real held-out species was applied to the simulated nodes (posterior variance relative to the refitted rate), and the original and recalibrated ratios were compared by their AUC for an ancestor closer to the truth than the average species, their rank correlation with the error and the mean $z^2$. Living descendants: in one replicate of nine processes (Brownian motion, trend, Ornstein–Uhlenbeck processes of 5, 10, 20 and 40 million years or the half-life fitted for plants, jumps, variable rates, random extinction of half the species), the error of each reconstructed ancestor was compared with that of four estimates taken from the training species below the node, with their simulated measurement error: the descendant with the fewest splits below the node (ties broken by the smallest measurement error; the tree is ultrametric, so all descendants are equally far in time), a random descendant, the unweighted mean of the descendants, and the descendant closest to the true ancestor. Pagel’s $\lambda$: ancestors were also reconstructed with the tip covariance $s^2(\lambda V + (1 - \lambda)\,\mathrm{diag}\,H) + E$, the node–tip covariance $\lambda s^2 L$ and the rate refitted, for $\lambda = 0.8$ to 1; tips simulated under $\lambda = 0.9$ and 0.95 and under Brownian motion were reconstructed under Brownian motion and under $\lambda = 0.95$. Results given here only: over the 14 processes, ancestors with a ratio below 0.5 were closer to the true ancestor than the average species in more than 99.7% of cases and those above 2 in as few as 28% (strong pulls), with a median cosine of 0.70–1.00 between the reconstructed and the true change; the reconstruction was closer than the mean of the descendants in 73–99% of nodes and closer than the descendant nearest the true ancestor in 76–100%, its median error being 0.49–0.71 times that of the closest descendant. On the real data, half-lives of 10 and 20 million years lower the $R^2$ of leave-one-out by 0.020–0.068 and 0.002–0.014, and $\lambda = 0.95$ raises it by 0.004–0.012. Under $\lambda$, the Brownian intervals give a mean $z^2$ of 0.84–1.01 and those of $\lambda = 0.95$ of 0.86–1.02; under Brownian motion, those of $\lambda = 0.95$ give 1.28–1.48. The recalibrated ratio separates ancestors closer to the truth than the average species no better than the original one (AUC equal or lower) and follows their error less closely (lower rank correlation); it brings bird intervals closer to right under strong pulls (mean $z^2$ 2.4 and 1.9 before, 1.2 and 1.0 after, for half-lives of 10 and 20 million years) but makes plant ancestors overconfident (1.0–2.8 before, 1.2–4.2 after). **Fossil penguins hidden.** The joint Brownian model of profile and log mass with dated fossils (**Result 5**) was refitted with the fossil penguins of Ksepka et al. (2023) removed (37 of the 38; Madrynornis, sister to Eudyptes, was kept), with the 16 above 30 kg removed, and with no fossil.

**Training sets of the generators.** Hold-out stage: steps 0 to 900,000 without the held-out species (346 bird species, 611 plant species), on 728,780 images of 6,576 bird species and 10,395,436 images of 36,875 plant species (all organs; at most 110 images per species and organ in memory at a time, 5,957,143 in all, redrawn during training so that every image is seen). All-species stage: from the hold-out weights at step 900,000 to step 1,000,000, with every species, on 768,192 images of 6,922 bird species and 10,613,064 images of 37,486 plant species (6,070,183 in memory at a time). In both stages 0.2% of images are kept aside for validation. Exact counts at each step, from the harvest to the tree analyses, are in **Supplementary Table S1**, and the number of images per species in **Supplementary Fig. S7**.

**Fréchet distances, precision, recall and judges.** Two comparisons, both judged without DINOv3. (i) Held-out species, never seen by the hold-out generator: their crops were pooled (birds: 38,337 crops from 38,336 iNaturalist images of 337 species; flowers: 110,235 from 76,448 images of 516 species; leaves: 48,264 from 24,797 images of 401 species), the images were shuffled (seed 0) and one crop drawn at random from each; the first 3,000 images form R1 and the next 3,000 R2, so that no image contributes to both. Each R1 crop gave one generated image, conditioned on its own DINOv3 vector and orientation with a fresh noise (50 steps), by the hold-out generator at step 900,000 and, for comparison, by the all-species generator at step 1,000,000; generated images were compared with R2, and R2 with R1 gives the floor. Precision and recall were computed against R2, since generated images follow the vectors of R1. (ii) Training species, held-out profiles and ancestors: for each set, two real crops of each of 3,000 random training species, drawn at random among the crops the generator was trained on (the white-background latents, with the validation photos and, for birds, the cut birds left out) and from different iNaturalist images, were decoded on a white background; images were generated by the hold-out generator at step 900,000 from the profiles of the same species (birds without pose condition, like plants), from the true and the predicted profiles of held-out species (two noises each) and from up to 200 ancestors in each of five age classes (0–2, 2–10, 10–20, 20–40 and over 40 Ma). Every image was encoded at 128 pixels by Inception-v3 (pool features of pytorch-fid), DINOv2 ViT-L/14 (class token) and MAE ViT-L/16 (mean of the patch tokens). Fréchet distances (FID, FD-DINOv2) and KID were measured at equal n (over 2 to 5 random draws in ii), with the second real sample at the same n as floor; precision and recall with $k = 3$ nearest neighbours in DINOv2 features (Kynkäänniemi et al. 2019); a classifier two-sample test by standardised logistic regression with 5-fold cross-validation, with the two real samples as control. For the MAE judge, each species centroid is the mean MAE feature of up to 16 real crops, read in the same way; an image is assigned to the centroid of highest cosine, both centred on the mean of all crops, and a real crop is scored against centroids that leave it out (**Supplementary Fig. S8**; **Supplementary Table S3**).

**Half-way images between distant birds.** For 200 pairs of training species of the analysis tree from different orders (the more distant half of such pairs), profiles were interpolated linearly at t = 0, ¼, ½, ¾ and 1 and generated with two noises (hold-out generator, step 900,000, white background, reference pose). Each image was re-encoded by DINOv3 and its distance measured to the nearest profile among all 6,576 species that trained the generator and to the nearest of their 730,291 training images. A half-way image lies beyond living species when this distance exceeds the 95th percentile of the same distance for images generated from real species profiles (**Supplementary Fig. S9**).

**Website construction and films.** The website (https://biocompibens.github.io/ancestral-view-site/) shows the three final trees (birds, 6,680 species and 6,679 ancestors; flowers, 15,562 and 10,974; leaves, 9,754 and 7,830; see Species of the website and of the generators, above). It is a static page that runs in the browser and computes nothing: the image of every species and ancestor, four posterior draws of every ancestor and the film of every branch were generated in advance by the all-species generator at step 1,000,000; they are downloaded once and then kept by the browser. Each tree is drawn as a circular phylogeny, with living species on its border and ancestors at its nodes. Selecting a node shows the image of its posterior mean, its four posterior draws, its age and its uncertainty / distinctness ratio (**Result 4**). A film plays the lineage of a species backward or forward in time, or the path between two species through their common ancestor; the part of a film beyond the confidence limit (ratio above 1) is shown under a white veil that can be removed. Along each branch, the DINOv3 profile moves from the parent to the child on the great circle of the sphere of real profiles (spherical interpolation around their mean); one image is generated about every 2 million years, with extra images where two neighbouring images differ much, always from the same noise and in the same reference pose for a whole tree, and the browser cross-fades between consecutive images. A short tutorial and stories taken from this study complete the page. The images between two ancestors are a visual aid: they are not reconstructions, and no measurement uses them. Some films show discontinuities, such as a leaf whose base and tip swap, or a bird whose head jumps between two positions. They arise because the generator is given no landmark that would fix the orientation of the object, such as the base of a leaf, and because profiles interpolated between two distant ancestors can lie far from any real species, where the generator hesitates between two poses. These discontinuities only make the passage from one ancestor to the next less smooth; they say nothing about the quality of the reconstructions, since the image of each ancestor is generated from its own profile, independently of the films.

### Supplementary figures

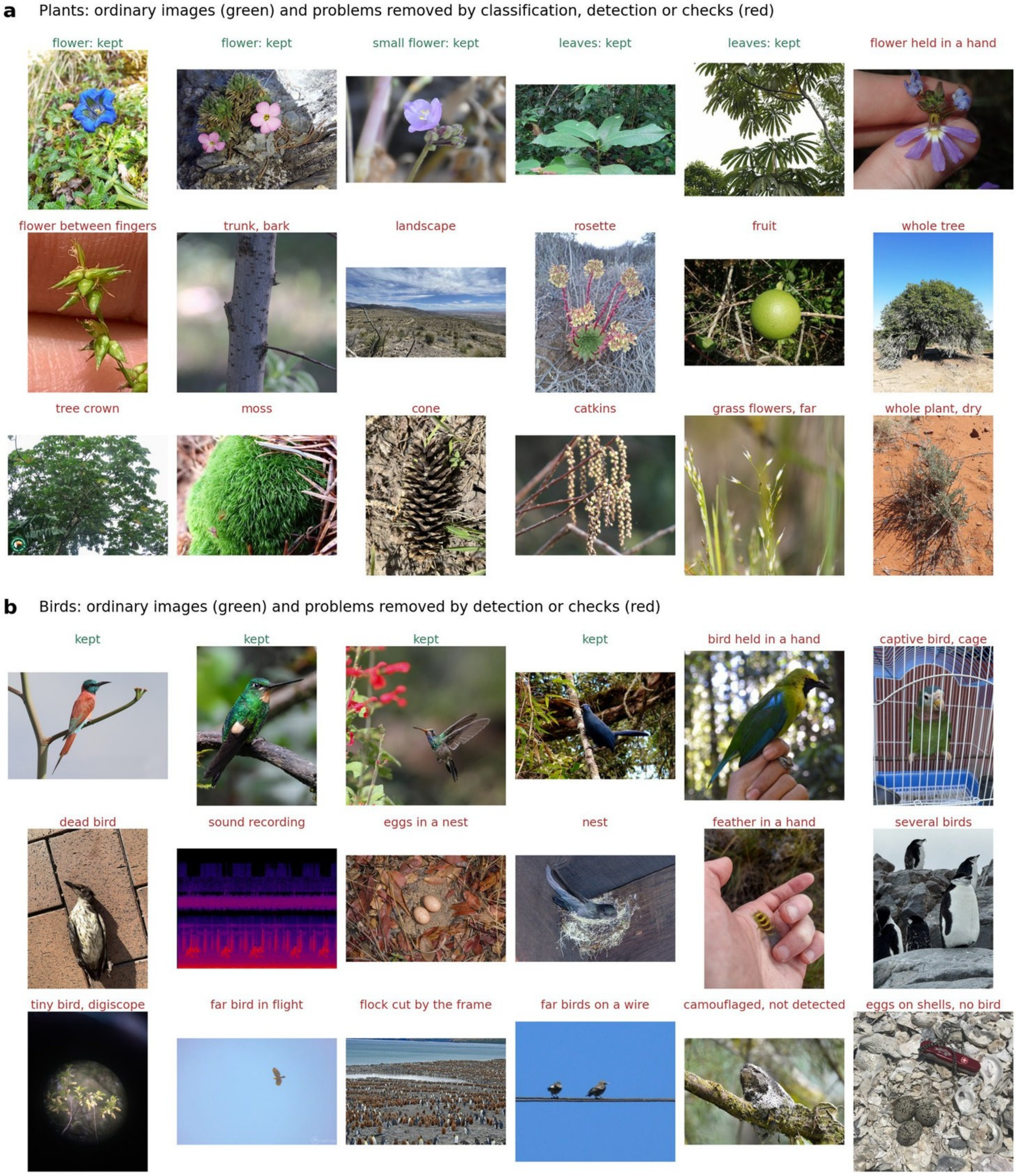


**Supplementary Figure S1. Raw iNaturalist images, before any processing.** a, Plants; b, birds. Green titles: ordinary images, from which objects were kept. Red titles: frequent problems, all removed automatically. Plants: hands, herbarium sheets, screenshots, landscapes and whole trees, mosses, cones, fruits, rosettes, distant grass flowers and dry whole plants, removed by the subject classifier on the whole image (flower or leaf, $p > 0.6$), the hand detector ($p < 0.5$), the Grounding DINO prompts and the Qwen2.5-VL checks of each crop. Birds: birds held in a hand or in a cage, dead birds, printed pages and camera screens, nests, feathers, several birds in one box, tiny or distant birds, silhouettes in flight and flocks cut by the frame, removed by Grounding DINO, Qwen2.5-VL and the size, sharpness and edge rules. Images are shown whole (white bands pad them to a square). They were downloaded again from iNaturalist for this figure only: the harvest stores no image. All images are under CC0 or CC BY licences; authors, licences and observation numbers: **Supplementary Table S2**.

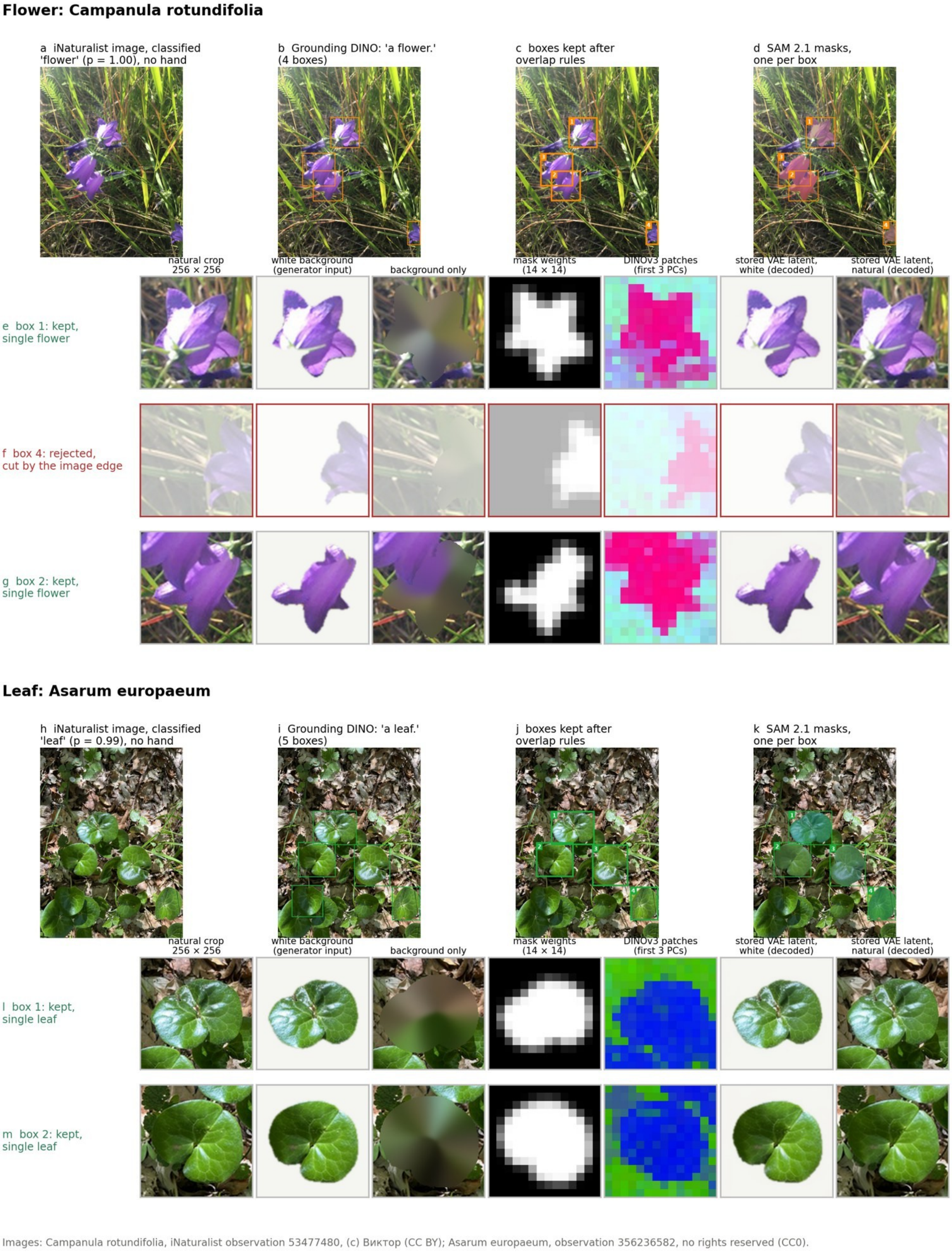


**Supplementary Figure S2. From one iNaturalist image to stored embeddings, for a flower and a leaf.** Top, flower (Campanula rotundifolia). a, iNaturalist image, classified by its subject (‘flower’; images with a hand or another subject are not processed). b, Grounding DINO boxes for ‘a flower.’. c, Boxes kept after overlap rules. d, SAM 2.1 masks, one per box. e–g, For three boxes: natural crop (256 × 256), white-background crop given to the generator, background only, mask weights (14 × 14, used to average the DINOv3 patches of the object), first three principal components of the DINOv3 patches, and the stored VAE latents decoded on white and natural backgrounds. e and g are kept as single flowers after checks by Qwen2.5-VL; f is rejected, cut by the image edge. Bottom, leaf (Asarum europaeum). h, iNaturalist image classified ‘leaf’. i, Grounding DINO boxes for ‘a leaf.’. j, Boxes kept. k, SAM 2.1 masks. l, m, Two kept leaves, with the same columns as e–g. Birds follow the same chain with one bird per image (**Supplementary Fig. S3**). Images: Campanula rotundifolia, iNaturalist observation 53477480, © Виктор, CC BY; Asarum europaeum, observation 356236582, CC0 (**Supplementary Table S2**).

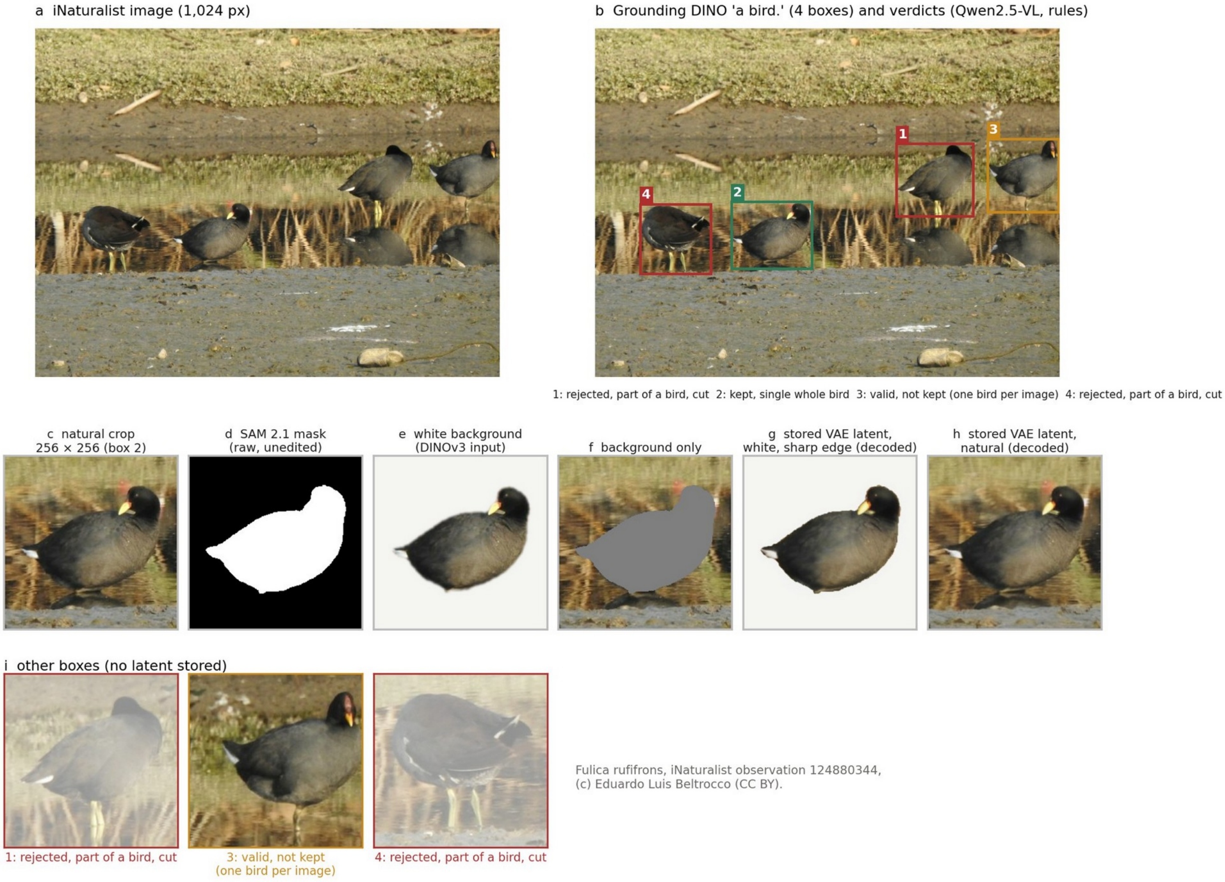


**Supplementary Figure S3. From one iNaturalist image to stored embeddings, for birds.** a, iNaturalist image (Fulica rufifrons, 1,024 px). b, Grounding DINO boxes for ‘a bird.’ (at most four, not overlapping) and verdicts. Box 2 is kept: it is the largest bird that passes every check (a single whole bird for Qwen2.5-VL, not captive, sharp, not cut, not touching the edge of the image, compact mask, large enough). Box 3 also passes, but only one bird is kept per image: the largest passing one, if it covers at least half the area of the largest detection. Boxes 1 and 4 are rejected as parts of birds, cut. c, Natural crop of box 2 (square box with a 20% margin, 256 × 256). d, Raw SAM 2.1 mask, not edited. e, White-background crop given to DINOv3 (mask slightly eroded and blurred); its DINOv3 vector is the condition of the generator. f, Background only. g, h, Stored VAE latents, decoded: white background (used to train the generator) and natural background. i, The other boxes; no latent is stored for them. Image: iNaturalist observation 124880344, © Eduardo Luis Beltrocco, CC BY.

#### a Birds

Algerian nuthatch *Sitta ledanti*

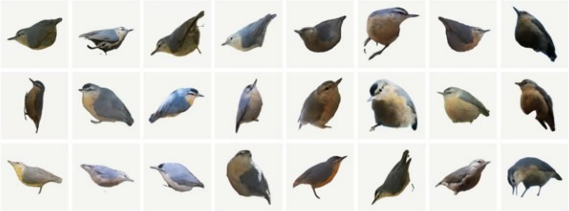

hooded grebe *Podiceps gallardoi*

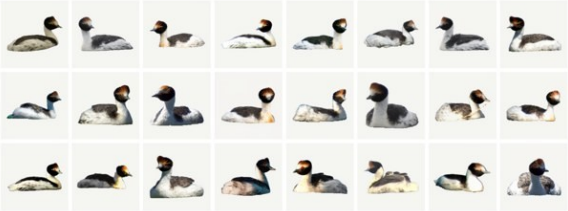

Sudan golden sparrow *Passer luteus*

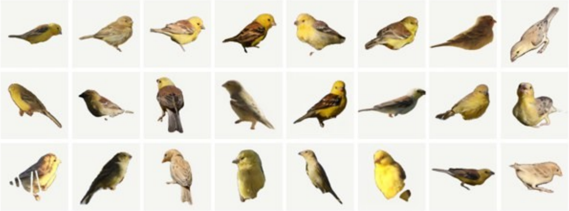

Barbary partridge *Alectoris barbara*

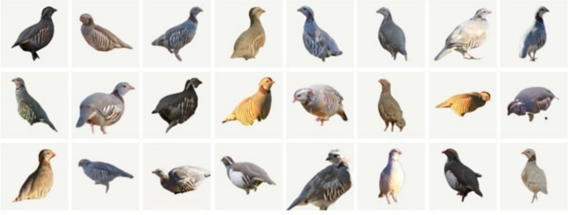

#### b Flowers

blue morning glory *Ipomoea indica*

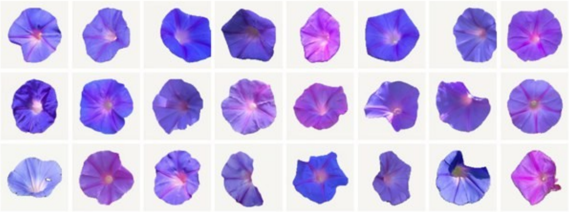

hedge bindweed *Calystegia sepium*

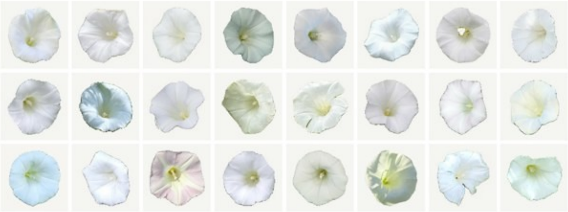

alpine buttercup *Ranunculus alpestris*

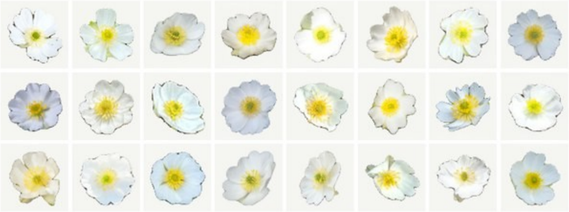

giant arrowhead *Sagittaria montevidensis*

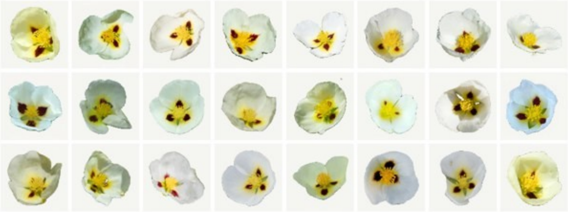

#### c Leaves

chocolate vine *Akebia quinata*

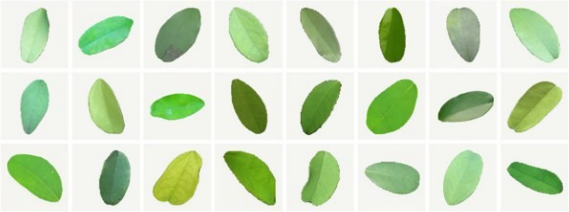

hobblebush *Viburnum lantanoides*

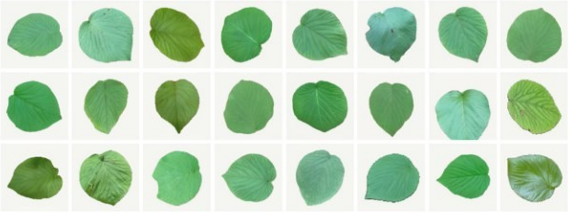

Dutchman's pipe *Aristolochia macrophylla*

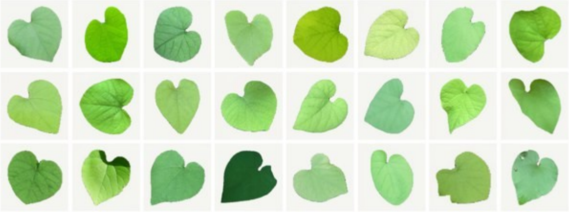

water shield *Brasenia schreberi*

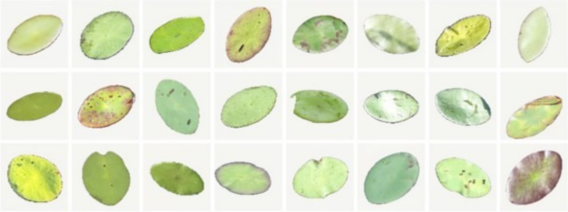

**Supplementary Figure S4. Images of one species share its features.** Real images, decoded from the stored latents (white background): for each of four species per set, the 24 objects closest to the species profile among complete objects with a compact mask (solidity ≥ 0.75 for birds, whose beak, tail and legs lower it, and ≥ 0.9 for plants) and with background all around (failed crops left out). a, birds: Algerian nuthatch, hooded grebe, Sudan golden sparrow, Barbary partridge. b, flowers: blue morning glory, hedge bindweed, alpine buttercup, giant arrowhead. c, leaves: chocolate vine, hobblebush, Dutchman’s pipe, water shield. Species chosen among those with enough images under CC0 or CC BY licences. Pose, light and age vary; colour pattern and shape stay those of the species. Masks are the raw SAM 2.1 masks: a branch in front of a bird leaves a gap, as everywhere in the harvest. Authors, licences and observation numbers: **Supplementary Table S2**.

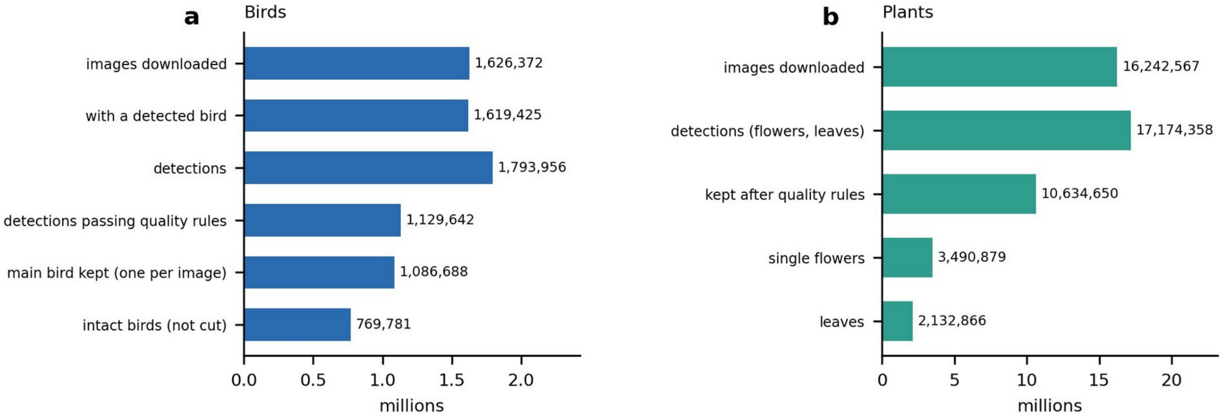


**Supplementary Figure S5. Harvest funnel.** a, Birds (6,922 species): images downloaded from iNaturalist, images with a detected bird, detections, detections passing the quality rules (content, blur, cut-off, fragments, size, captive birds), main bird kept (one per image), and intact birds, not cut by an object in front of them. b, Plants (37,784 species): images downloaded, detections of flowers and leaves (several per image), objects kept after quality rules (blur, cut-off, duplicates, fragments, non-natural), and the two sets analysed, single flowers and leaves; the other kept objects are not analysed.

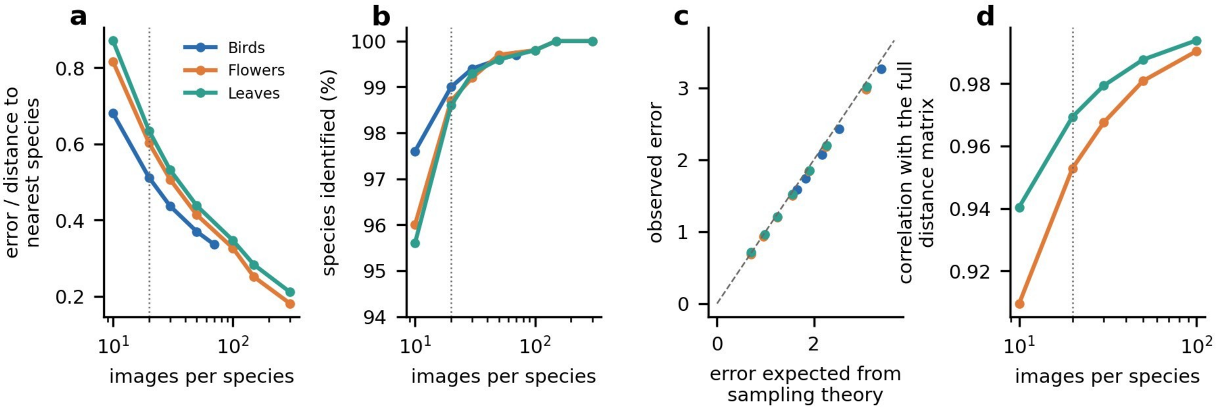


**Supplementary Figure S6. A few dozen images give a reliable species profile.** For 500 well-imaged species per set, half of the images form a reference profile and n images drawn 20 times from the other half form a test profile. a, Error of the test profile divided by the distance from the species to its nearest neighbour. b, Share of test profiles closer to their own reference than to any other species. c, Observed error against the error expected from sampling theory ($\mathrm{tr}\,\Sigma / n$); dashed: identity. d, Correlation between the distance matrix built from n images per species and the matrix built from all images (plants, 2,665 species per organ). Dotted lines: 20 images, the threshold used in all analyses. Species qualify with at least 150 images (birds) or 200 (flowers, leaves); the reference profile is the mean of half of their images: median 80 images per species for birds (range 75–104), 127 for flowers (100–899) and 123 for leaves (100–929).

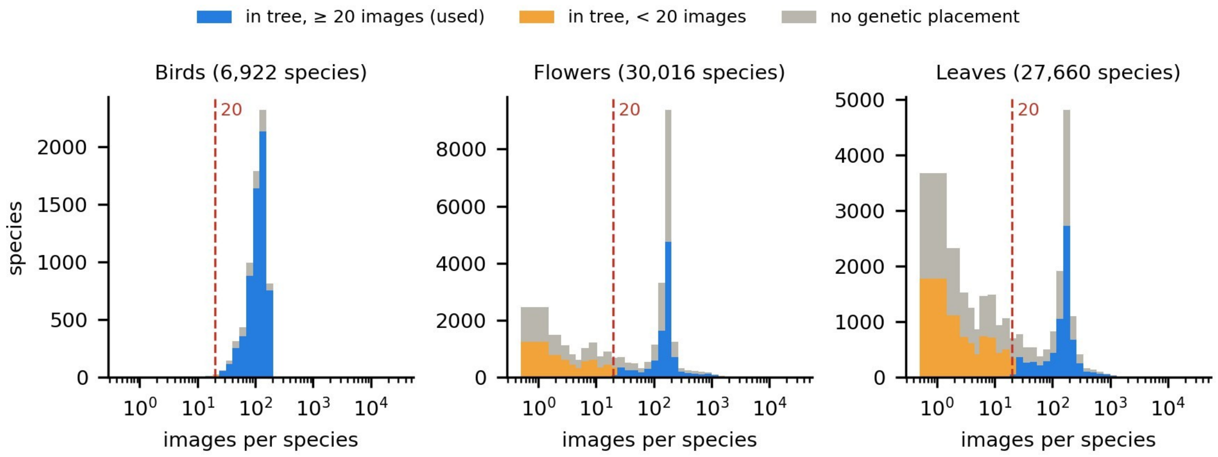


**Supplementary Figure S7. Most species with a genetic placement have more than 20 images.** Number of kept images per species (log scale) for birds (intact birds) and for each plant organ, over every harvested species with at least one kept image of that organ. Blue: species placed in the genetic tree with at least 20 images, used in the tree analyses; orange: placed in the tree but with fewer than 20 images (the threshold applies after the 10% trimming of the profile); grey: no genetic placement. Dashed line: 20 images. Every species, grey and orange included, is used to train the generators. Counts in **Supplementary Table S1**.

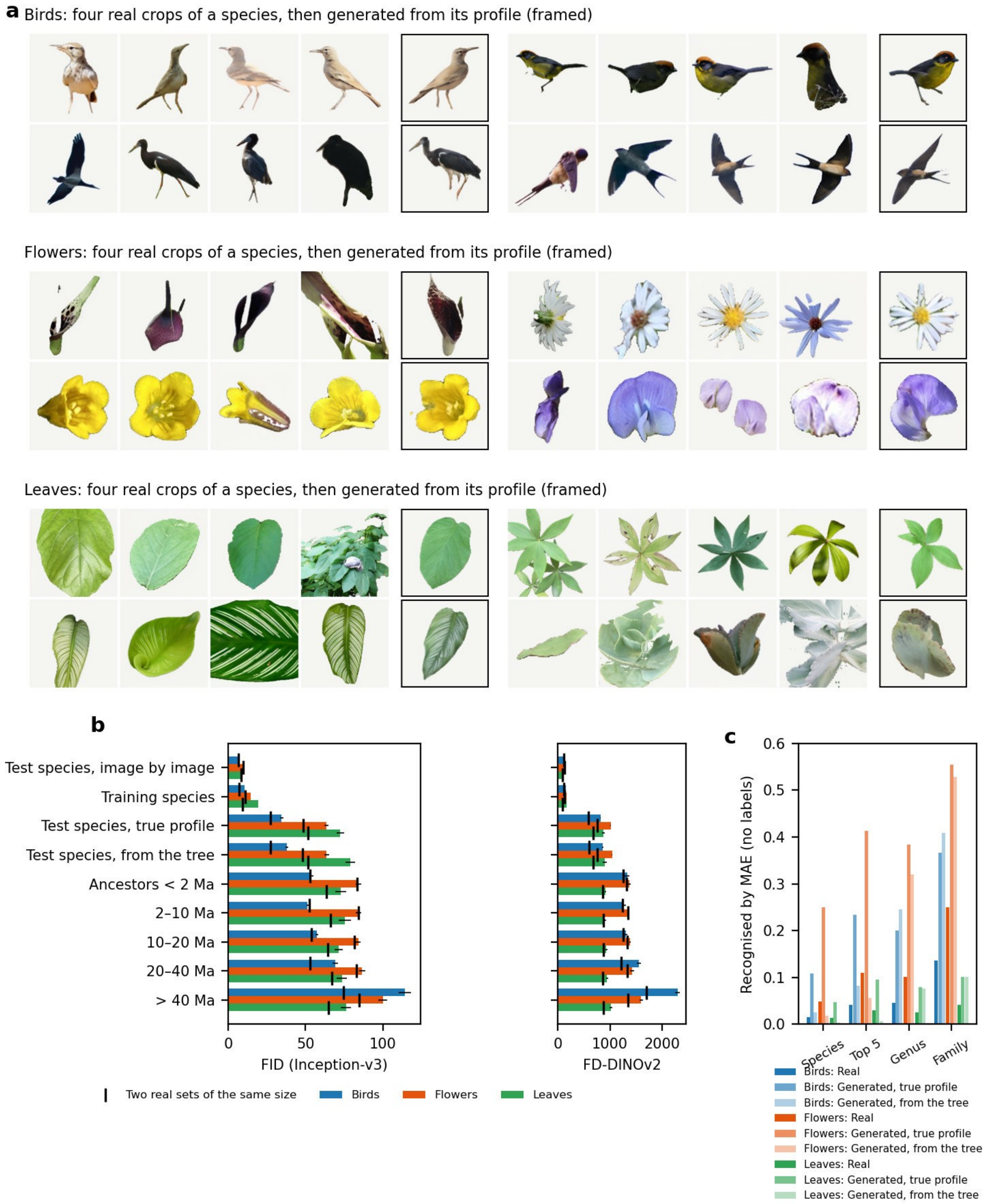


**Supplementary Figure S8. Image quality, judged without DINOv3.** a, For four species in each set that differ in appearance (the four farthest apart in profile among 40 species drawn at random with at least four training crops under a CC0 or CC BY licence), four real crops of the species (left, unframed; crops the generator was trained on, each decoded from its white-background latent; credits: **Supplementary Table S2**) and the image generated from the profile of the same species (right, framed; hold-out generator, step 900,000; birds, like plants, without pose condition). b, Fréchet distance to real crops in the features of Inception-v3 (FID) and of DINOv2 ViT-L/14 (FD-DINOv2), at equal size (mean and s.d. over draws), for images of held-out species each generated from the DINOv3 vector of one real image and compared with 3,000 real images of other iNaturalist images (first row; hold-out generator), for images generated from training species, from held-out species (their true profile, and the profile predicted from the tree) and from ancestors by age; black ticks: two sets of real crops of the same size, the floor that sampling alone gives at that size. c, Species, genus and family of held-out species recognised by an encoder trained without any label (MAE ViT-L/16; nearest species centroid of real crops), from real crops and from generated images; chance at the species level is 1 in 6,189 (birds), 9,849 (flowers) and 6,971 (leaves).

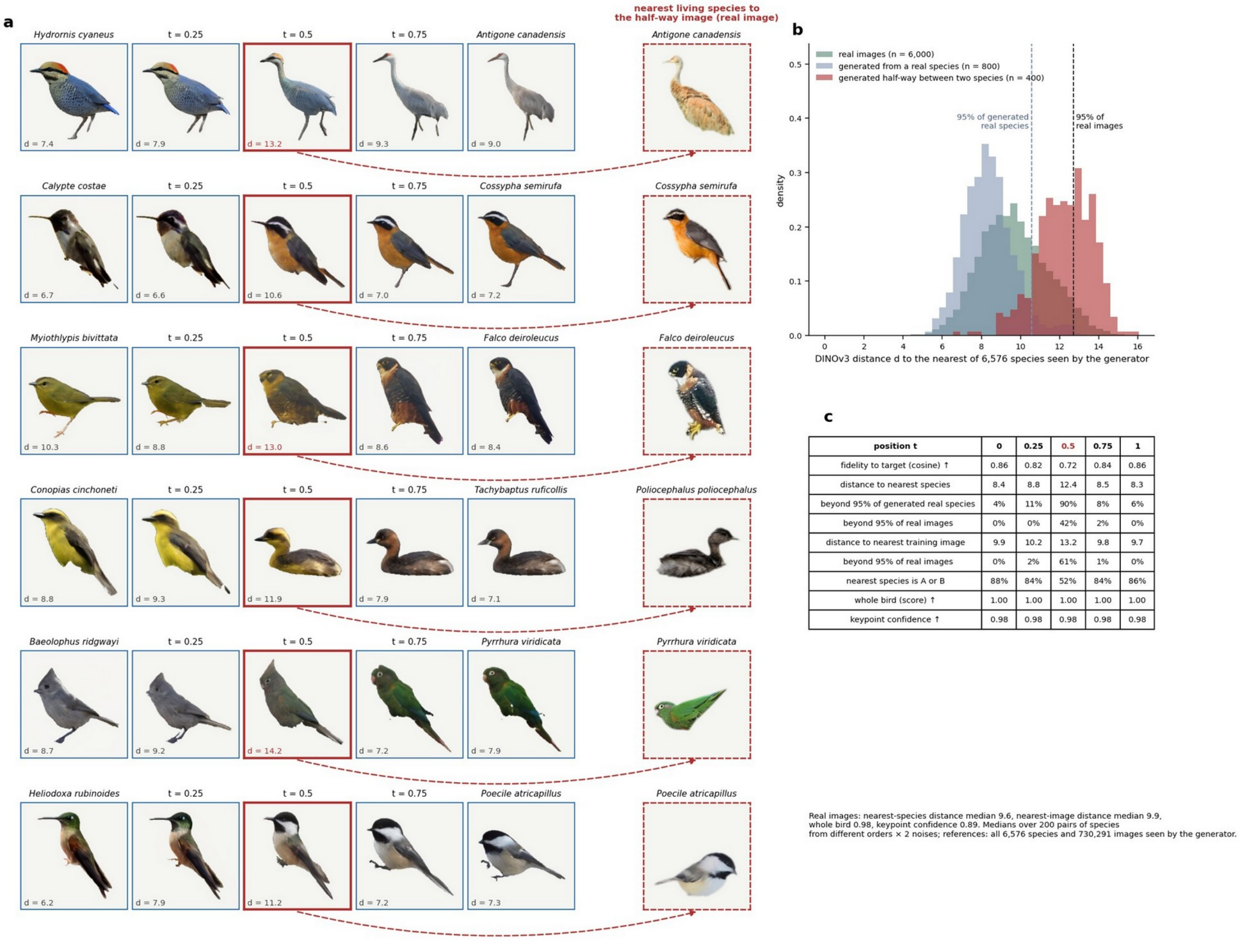



**c**

| position t | 0 | 0.25 | 0.5 | 0.75 | 1 |
| --- | --- | --- | --- | --- | --- |
| fidelity to target (cosine) ↑ | 0.86 | 0.82 | 0.72 | 0.84 | 0.86 |
| distance to nearest species | 8.4 | 8.8 | 12.4 | 8.5 | 8.3 |
| beyond 95% of generated real species | 4% | 11% | 90% | 8% | 6% |
| beyond 95% of real images | 0% | 0% | 42% | 2% | 0% |
| distance to nearest training image | 9.9 | 10.2 | 13.2 | 9.8 | 9.7 |
| beyond 95% of real images | 0% | 2% | 61% | 1% | 0% |
| nearest species is A or B | 88% | 84% | 52% | 84% | 86% |
| whole bird (score) ↑ | 1.00 | 1.00 | 1.00 | 1.00 | 1.00 |
| keypoint confidence ↑ | 0.98 | 0.98 | 0.98 | 0.98 | 0.98 |

Real images: nearest-species distance median 9.6, nearest-image distance median 9.9, whole bird 0.98, keypoint confidence 0.89. Medians over 200 pairs of species from different orders × 2 noises; references: all 6,576 species and 730,291 images seen by the generator.

**Supplementary Figure S9. The generator can draw whole birds that match no living species.** a, Six pairs of species from different orders, drawn at random among distant pairs; generated sequence from species A ($t = 0$) to species B ($t = 1$) with the same noise, the half-way image framed in red, and, linked to it by a red arrow, a real image of the living species nearest to that half-way image (dashed red frame; CC0 or CC BY licence, credits in **Supplementary Table S2**); d, DINOv3 distance of each generated image to its nearest species, among all 6,576 harvested species except the held-out ones, that is, every species whose images trained the generator and not only those of the tree. b, Distribution of this distance for real images ($n = 6,000$), images generated from real species profiles ($n = 800$) and half-way images ($n = 400$); dashed lines: 95th percentiles of real images and of images generated from real species. c, Medians over 200 pairs × 2 noises (fidelity to the target vector, distance to the nearest species, novelty, distance to the nearest of the 730,291 images of these species and its novelty, whole-bird score, keypoint confidence). Hold-out bird generator, step 900,000, as in all quantitative tests; adding the 346 held-out species to the references leaves the share beyond real images unchanged (42%).

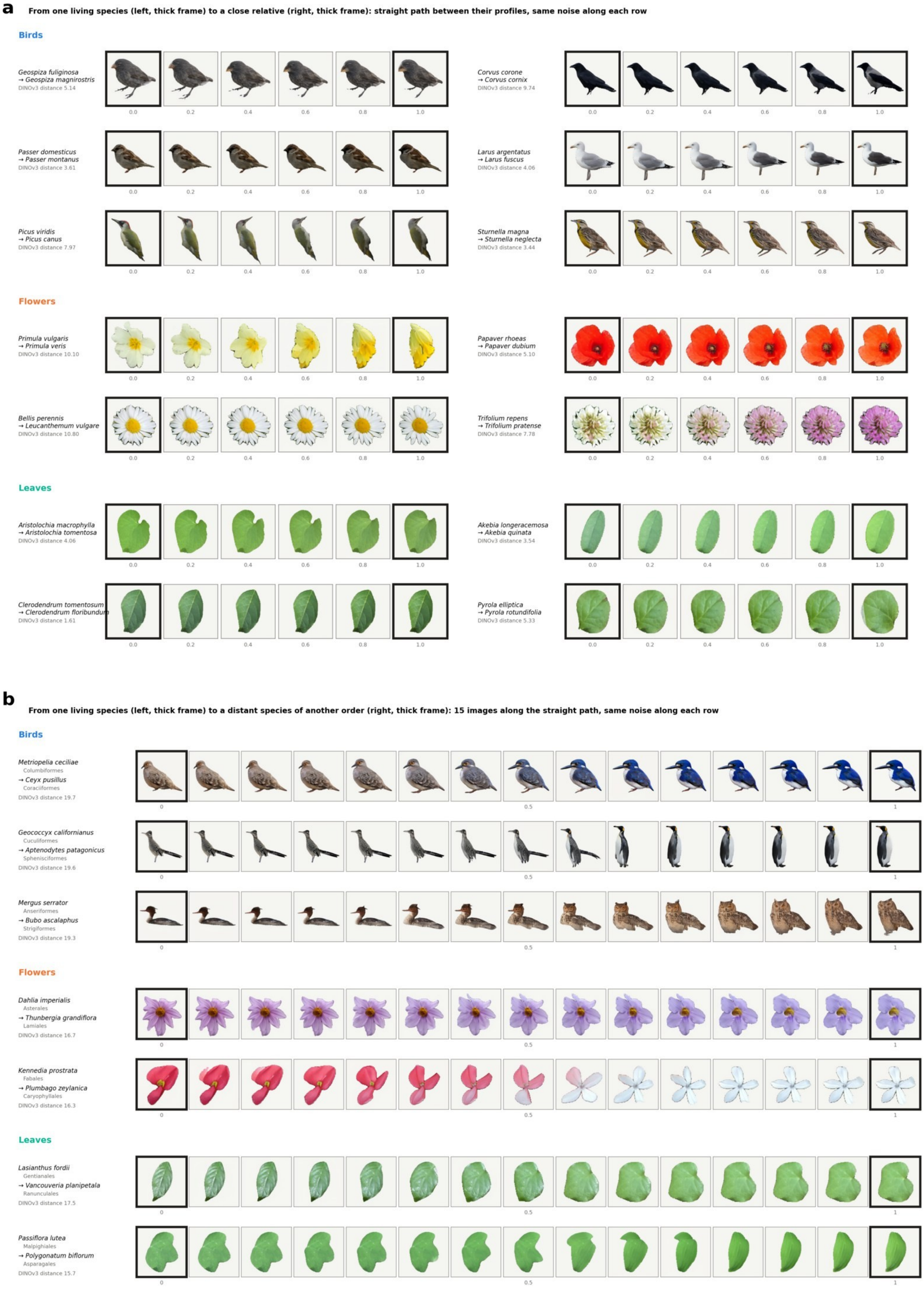

a
From one living species (left, thick frame) to a close relative (right, thick frame): straight path between their profiles, same noise along each row
Birds
Geospiza fuliginosa → Geospiza magnirostris
DINOv3 distance 5.14
0.0 0.2 0.4 0.6 0.8 1.0
Corvus corone → Corvus cornix
DINOv3 distance 9.74
0.0 0.2 0.4 0.6 0.8 1.0
Passer domesticus → Passer montanus
DINOv3 distance 3.61
0.0 0.2 0.4 0.6 0.8 1.0
Larus argentatus → Larus fuscus
DINOv3 distance 4.06
0.0 0.2 0.4 0.6 0.8 1.0
Picus viridis → Picus canus
DINOv3 distance 7.97
0.0 0.2 0.4 0.6 0.8 1.0
Sturnella magna → Sturnella neglecta
DINOv3 distance 3.44
0.0 0.2 0.4 0.6 0.8 1.0
Flowers
Primula vulgaris → Primula veris
DINOv3 distance 10.10
0.0 0.2 0.4 0.6 0.8 1.0
Papaver rhoeas → Papaver dubium
DINOv3 distance 5.10
0.0 0.2 0.4 0.6 0.8 1.0
Bellis perennis → Leucanthemum vulgare
DINOv3 distance 10.80
0.0 0.2 0.4 0.6 0.8 1.0
Trifolium repens → Trifolium pratense
DINOv3 distance 7.78
0.0 0.2 0.4 0.6 0.8 1.0
Leaves
Aristolochia macrophylla → Aristolochia tomentosa
DINOv3 distance 4.06
0.0 0.2 0.4 0.6 0.8 1.0
Akebia longeracemosa → Akebia quinata
DINOv3 distance 3.54
0.0 0.2 0.4 0.6 0.8 1.0
Clerodendrum tomentosum → Clerodendrum floribundum
DINOv3 distance 1.61
0.0 0.2 0.4 0.6 0.8 1.0
Pyrola elliptica → Pyrola rotundifolia
DINOv3 distance 5.33
0.0 0.2 0.4 0.6 0.8 1.0
b
From one living species (left, thick frame) to a distant species of another order (right, thick frame): 15 images along the straight path, same noise along each row
Birds
Metriopelia ceciliae
Columbiformes
→ Ceyx pusillus
Coraciiformes
DINOv3 distance 19.7
0 0.5 1
Geococcyx californianus
Cuculiformes
→ Aptenodytes patagonicus
Sphenisciformes
DINOv3 distance 19.6
0 0.5 1
Mergus serrator
Anseriformes
→ Bubo ascalaphus
Strigiformes
DINOv3 distance 19.3
0 0.5 1
Flowers
Dahlia imperialis
Asterales
→ Thunbergia grandiflora
Lamiales
DINOv3 distance 16.7
0 0.5 1
Kennedia prostrata
Fabales
→ Plumbago zeylanica
Caryophyllales
DINOv3 distance 16.3
0 0.5 1
Leaves
Lasianthus fordii
Gentianales
→ Vancouveria planipetala
Ranunculales
DINOv3 distance 17.5
0 0.5 1
Passiflora lutea
Malpighiales
→ Polygonatum biflorum
Asparagales
DINOv3 distance 15.7
0 0.5 1

**Supplementary Figure S10. Translations between living species.** a, Close relatives. Each row goes in a straight line from the profile of one living species (left, $t = 0$) to that of a close relative (right, $t = 1$), with the same noise all along; all images are generated, and the two living species at the ends have a thick frame. Birds and flowers: pairs chosen by hand; leaves: sister species of the tree, both in training, the best imaged. The DINOv3 distance between the two profiles is given for each pair. Only what differs between the two species changes along a row: the beak of the ground finches, the grey mantle of the hooded crow, the darker back of the lesser black-backed gull, the colour of the clover head. b, Distant species of different orders: the best-imaged species of each large order (birds never seen in flight), paired by decreasing DINOv3 distance (15.7–19.7 for the pairs shown, against a median of 17.1 between bird species), each species used once; three bird, two flower and two leaf pairs, with 15 images per path, so that the change is seen to be gradual. Even across orders, every step is a whole organism: the dove turns into a kingfisher, the roadrunner into a penguin, the red Kennedia flower into a white Plumbago. Generators of a and b: hold-out generators of birds and plants, step 900,000, reference pose.

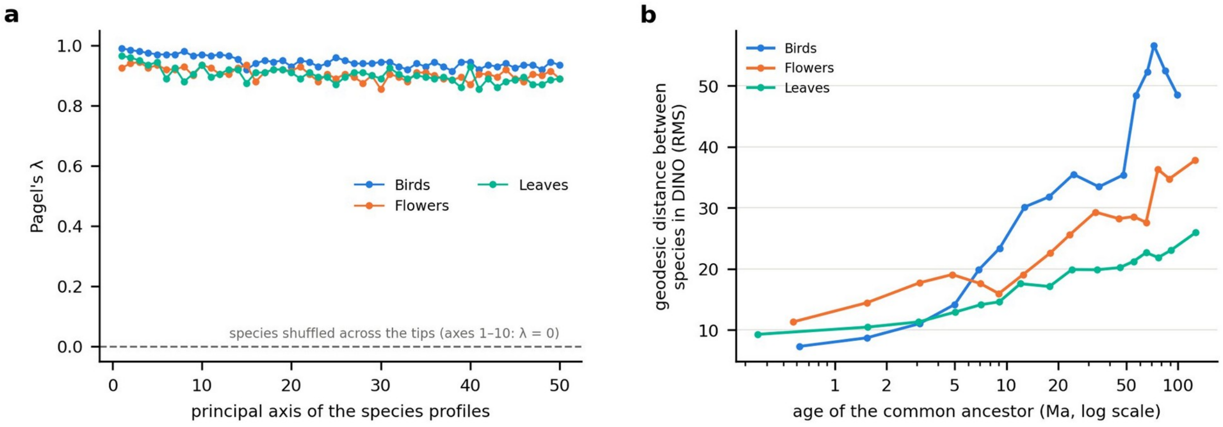


**Supplementary Figure S11. Phylogenetic signal on the 50 leading axes, and geodesic distance against time.** a, Pagel’s $\lambda$ of the first 50 principal axes of the species profiles (5,433 bird, 8,667 flower and 5,824 leaf species with at least 50 images). All 50 axes are significant after Bonferroni correction in every set. Dashed: with species shuffled across the tips, $\lambda$ is 0 on axes 1–10. b, Geodesic distance between species in DINO against the age of their common ancestor: root mean square distance along the 20-nearest-neighbour graph of species, which keeps growing with time, as Brownian motion predicts, whereas the Euclidean distance of **Fig. 2b** saturates.

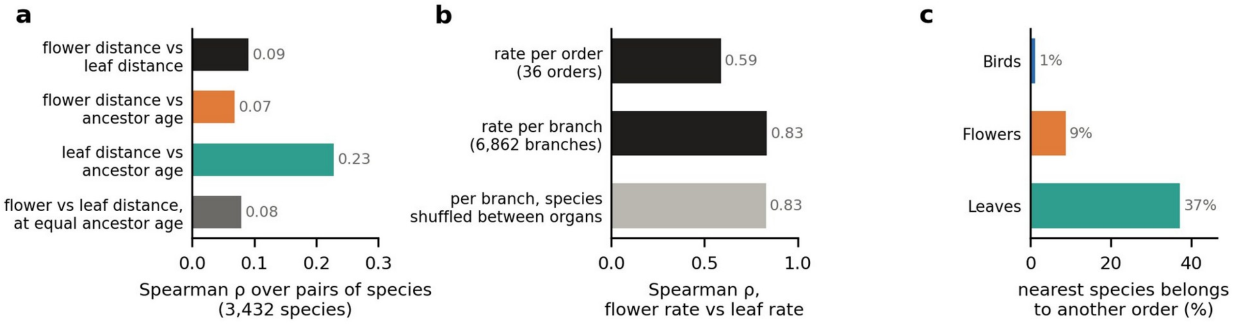


**Supplementary Figure S12. Flowers and leaves tell partly different stories (3,432 training species, held-out species excluded, with at least 20 images of both organs).** Each species is summarised by two profiles, the mean DINOv3 embedding of its flower images and that of its leaf images; a flower is never compared with a leaf directly. a, For every pair of species, the distance between their flower profiles and the distance between their leaf profiles: Spearman correlation between the two, between each and the age of the pair’s common ancestor, and between the two at equal ancestor age. Two species that differ in their flowers barely tend to differ in their leaves ($\rho = 0.09$). b, Evolutionary rates estimated separately for flowers and for leaves, then compared: per order (36 orders) and per branch of the tree (squared change of the reconstructed state over branch length, 6,862 branches). Per branch, the agreement ($\rho = 0.83$) is just as high when flower and leaf profiles are paired across shuffled species, so it reflects branch lengths rather than change shared by the two organs. c, Share of species whose nearest DINOv3 neighbour belongs to another order: leaves converge about four times more often than flowers; birds for reference.

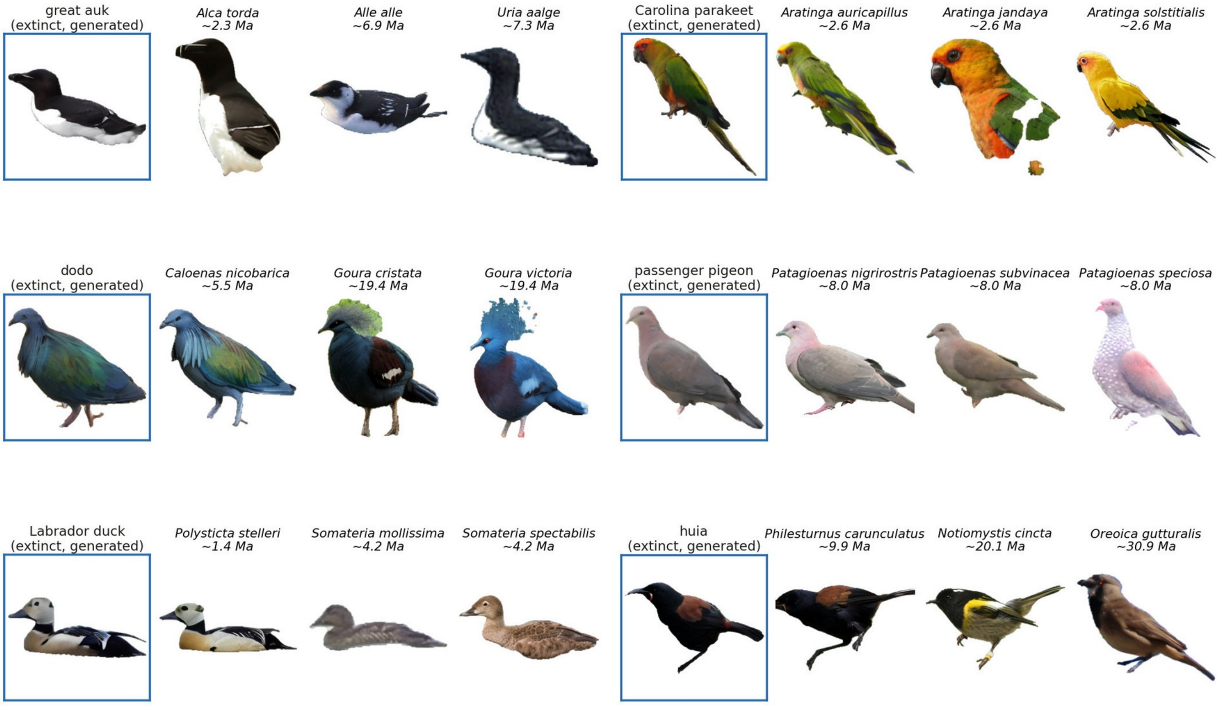



**Supplementary Figure S13. Extinct species beside their closest living relatives.** For each of the six extinct species of **Fig. 3e**: the image generated from the profile predicted at its place in the tree (framed), and real images of the three living species with images that are closest to that place (unframed). Closest: shortest path in BirdTree from the AVOTREX graft point (middle of the branch of the sister species or group); the age given is half that path, roughly the age of the common ancestor. Ties are kept in tree order. Real images: the image of each species closest to its profile, head to the left when possible, decoded from the stored latents, under CC0 or CC BY licences (credits: **Supplementary Table S2**). Hold-out bird generator at step 900,000, as in all tests; best of eight noises by the whole-bird score (**Supplementary Fig. S9**).

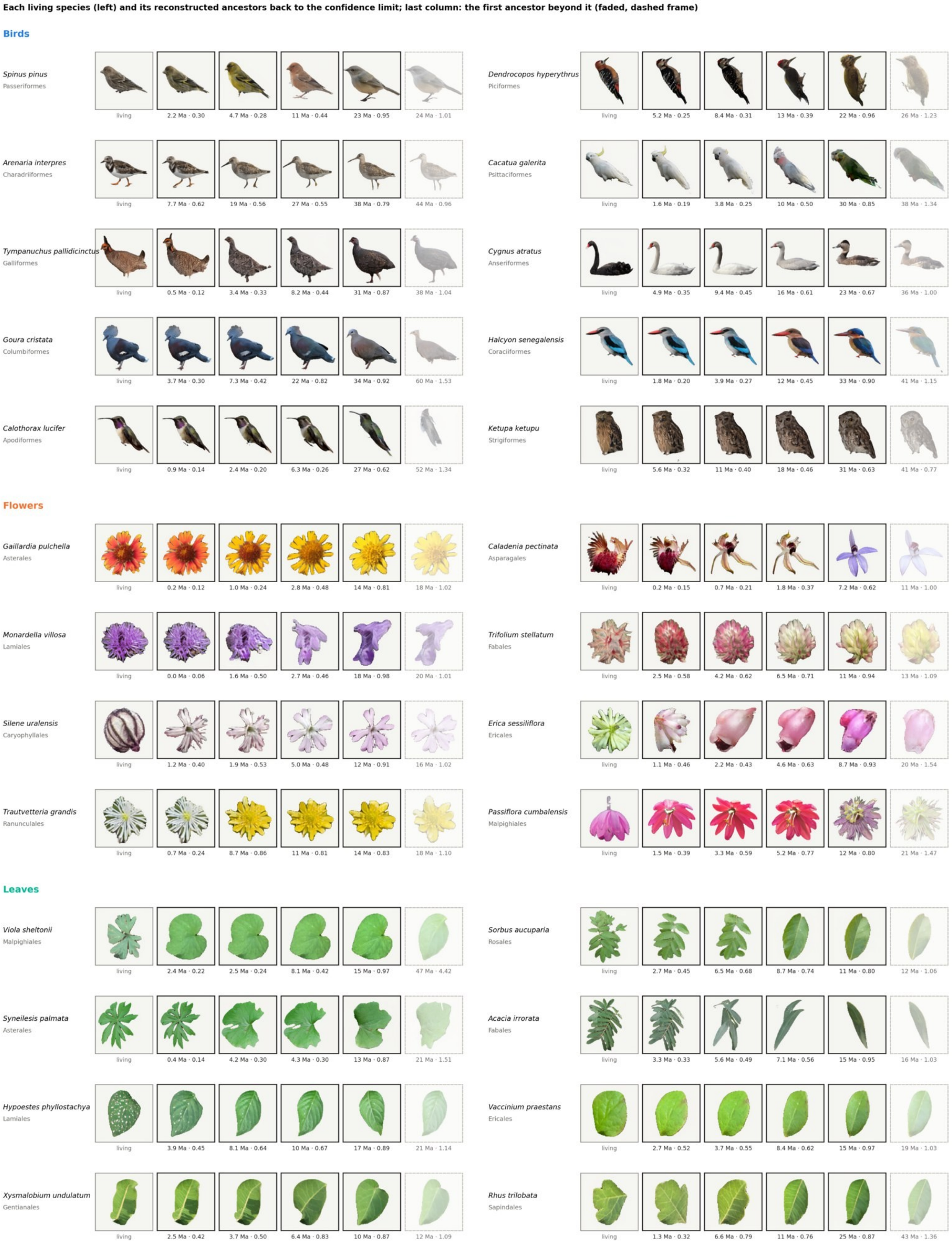


**Supplementary Figure S14. Histories of living species, back to the confidence limit.** One species per large order: 10 birds, 8 flowers, 8 leaves. In each order, among training species with at least 100 images (birds) or 60 images (plants), the one whose appearance changes most along its lineage (DINOv3 distance from the living species to its last trusted ancestor), with a confidence limit no older than 40 million years (birds) or 30 (plants); birds seen in flight in more than 10% of their images are left out. Left, the living species, generated from its profile; then four ancestors on its lineage, spread evenly in log(age) up to the last one that stands out from the average species by more than its own uncertainty; last column, faded, the first ancestor beyond that limit. Under each image: age of the node and ratio of uncertainty to distinctness (below 1, the ancestor can be drawn as a particular organism; **Result 4**). Brownian reconstruction on the trees of **Fig. 2**; one noise per row, the best of eight by the whole-bird score (**Supplementary Fig. S9**) for the whole row, so that only the profile changes along a row; birds: hold-out generator, step 900,000, reference pose, head to the left; plants: hold-out generator, step 900,000, reference pose of flowers and leaves. Over all training species, the confidence limit lies at a median of 23 million years in birds, 8 in flowers and 11 in leaves.

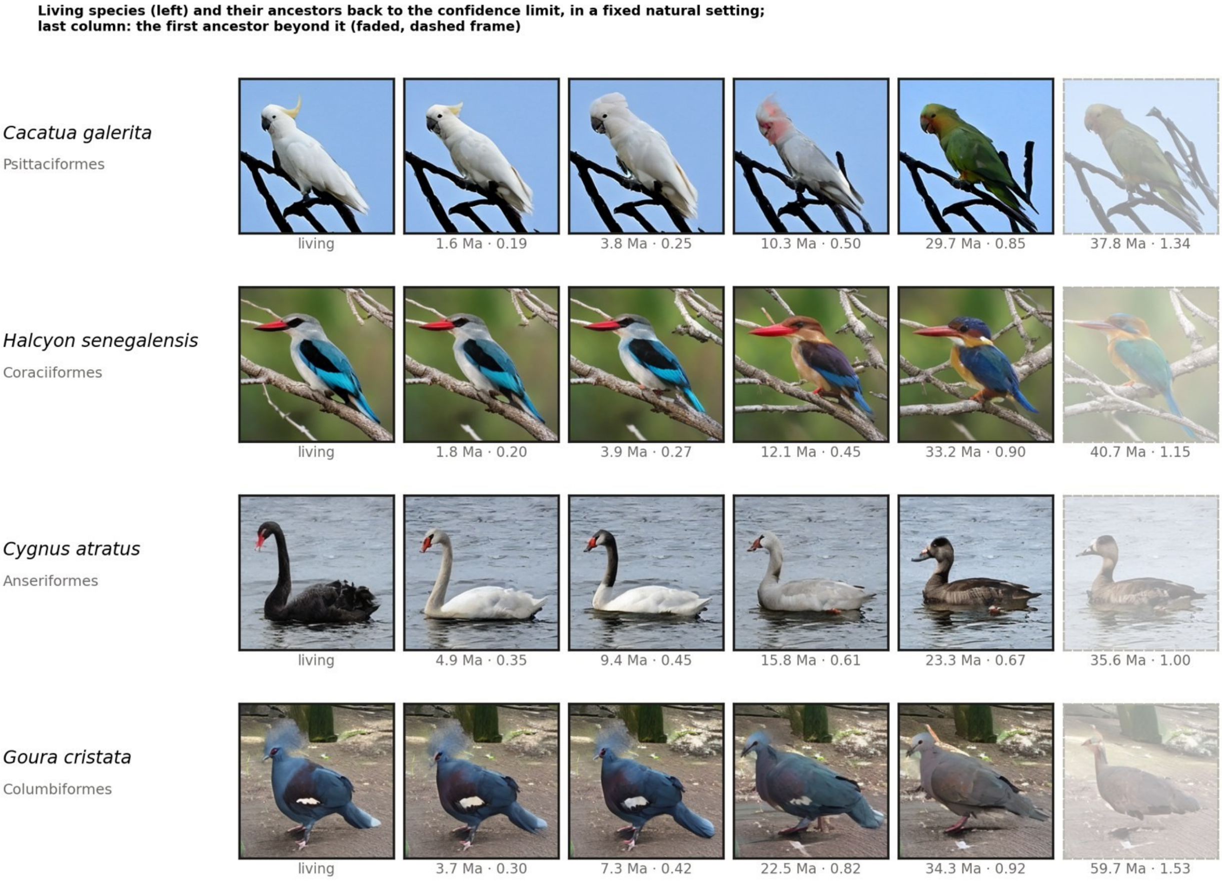


**Supplementary Figure S15. Histories of living species in a natural setting.** Four of the birds of **Supplementary Fig. S14**, from the same profiles, generated in natural-background mode, conditioned on the DINOv3 vector of the background of one real image of the species (among those closest to the mean background of the species), with the same background vector and the same noise along a row, so that only the bird changes; last column, faded with a dashed frame: first ancestor beyond the confidence limit. Hold-out bird generator, step 900,000, reference pose, as in **Supplementary Fig. S14**. The black swan descends from white swans, and the white cockatoo from a green parrot with a red face.

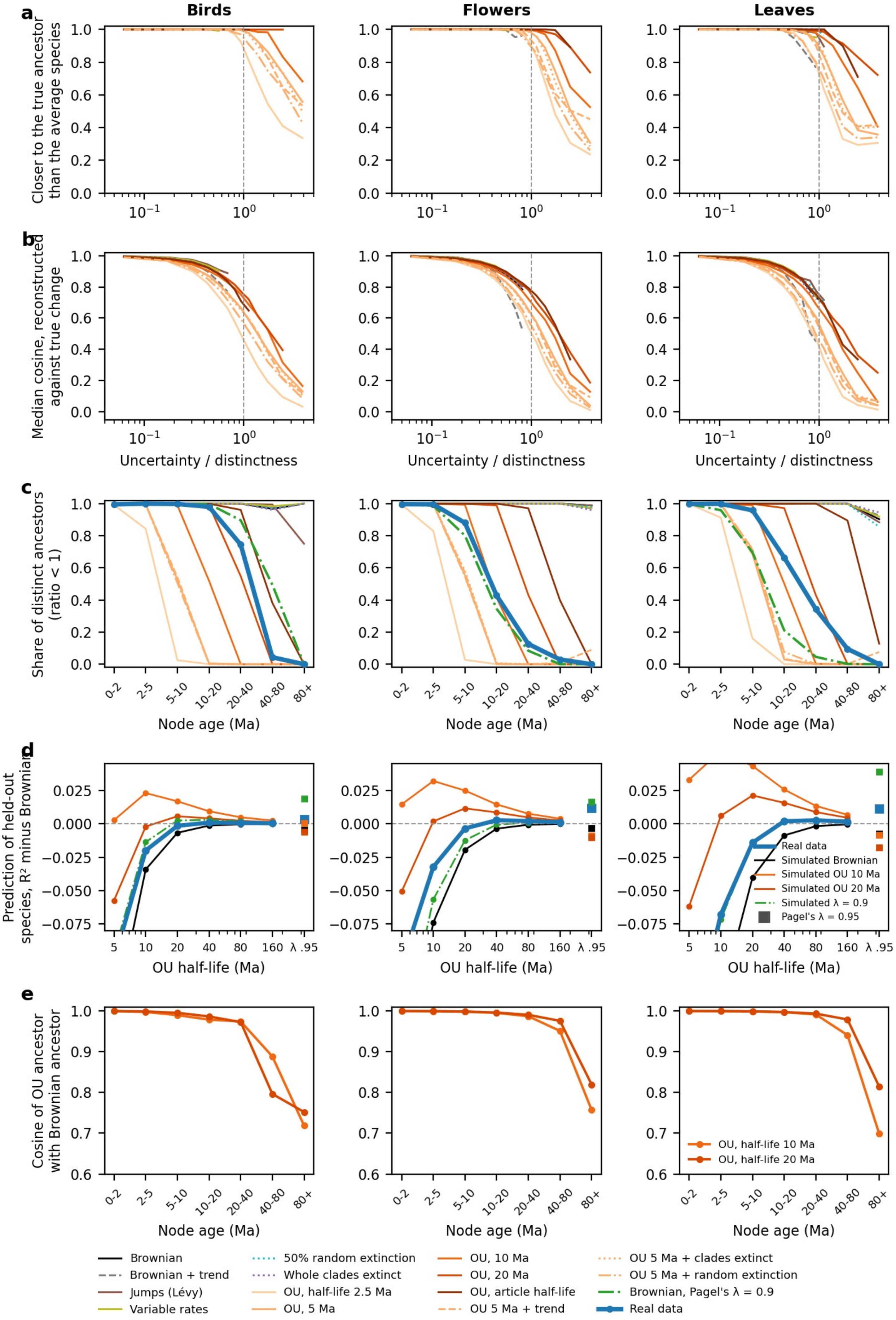

a
Birds
Flowers
Leaves
Closer to the true ancestor than the average species
0.0 0.2 0.4 0.6 0.8 1.0
$10^{-1}$ $10^{0}$
b
Median cosine, reconstructed against true change
0.0 0.2 0.4 0.6 0.8 1.0
$10^{-1}$ $10^{0}$
Uncertainty / distinctness
c
Share of distinct ancestors (ratio < 1)
0.0 0.2 0.4 0.6 0.8 1.0
0-2 2-5 5-10 10-20 20-40 40-80 80+
Node age (Ma)
d
Prediction of held-out species, $R^2$ minus Brownian
0.025 0.000 −0.025 −0.050 −0.075
5 10 20 40 80 160 λ .95
OU half-life (Ma)
Real data
Simulated Brownian
Simulated OU 10 Ma
Simulated OU 20 Ma
Simulated λ = 0.9
Pagel's λ = 0.95
e
Cosine of OU ancestor with Brownian ancestor
0.6 0.7 0.8 0.9 1.0
0-2 2-5 5-10 10-20 20-40 40-80 80+
Node age (Ma)
OU, half-life 10 Ma
OU, half-life 20 Ma
Brownian
Brownian + trend
Jumps (Lévy)
Variable rates
50% random extinction
Whole clades extinct
OU, half-life 2.5 Ma
OU, 5 Ma
OU, 10 Ma
OU, 20 Ma
OU, article half-life
OU 5 Ma + trend
OU 5 Ma + clades extinct
OU 5 Ma + random extinction
Brownian, Pagel's λ = 0.9
Real data

**Supplementary Figure S16. The uncertainty / distinctness ratio predicts the error of ancestors when the true ancestors are known, and ancestors become indistinct through variation proper to each species rather than through a strong pull.** Profiles simulated on the three article trees, in the 1,024 dimensions and with the measurement error of each species, under 14 processes (lines; Supplementary Text), then reconstructed with the Brownian model of the article. a, Share of ancestors closer to the true ancestor than the average species, against the ratio announced by the reconstruction (bins with at least 30 nodes; two replicates per process). b, Median cosine between the reconstructed and the true change from the average species. c, Share of distinct ancestors (ratio < 1) by node age: real data (blue) against the simulated processes; the real data lose distinct ancestors as fast as Ornstein–Uhlenbeck processes with half-lives of 10–20 million years and as Brownian motion with Pagel’s $\lambda = 0.9$ (green, dash-dotted; one replicate). d, Prediction of held-out species ($R^2$ of exact leave-one-out minus that of Brownian motion) under Ornstein–Uhlenbeck processes of increasing half-life and under Pagel’s $\lambda = 0.95$ (squares), for the real data (blue) and for tips simulated under Brownian motion, Ornstein–Uhlenbeck processes of 10 and 20 million years and Brownian motion with $\lambda = 0.9$: prediction recovers each simulated process, and the real data are best predicted by $\lambda$, not by a strong pull. e, Median cosine between the ancestors reconstructed under Ornstein–Uhlenbeck processes of 10 and 20 million years and the Brownian ancestors, by node age (real data). Dashed line in a and b: ratio = 1.

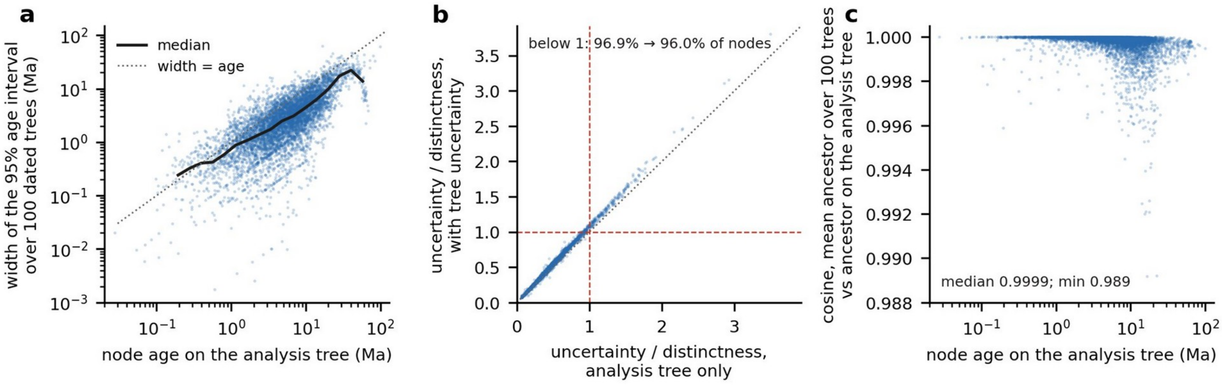


**Supplementary Figure S17. The uncertainty of the bird tree barely changes the ancestors.** The same Brownian reconstruction on each of the 100 dated trees of Aves 1.7, pruned to the species of the analysis tree; every node of the analysis tree (6,188, one point each) is followed in each tree by the common ancestor of its species, which exists in all 100 trees (only the dates vary). a, Width of the 95% interval of the node’s age over the 100 trees against its age on the analysis tree (log scales); line: median by age bin; dotted: width equal to age. b, Ratio of posterior uncertainty to distinctness (distance from the average bird) on the analysis tree alone and with tree uncertainty added (mean posterior variance plus variance of the state across trees); dashed: ratio 1, below which an ancestor stands out from the average bird (96.9% of nodes, 96.0% with tree uncertainty). c, Cosine between the mean ancestor over the 100 trees and the ancestor on the analysis tree.

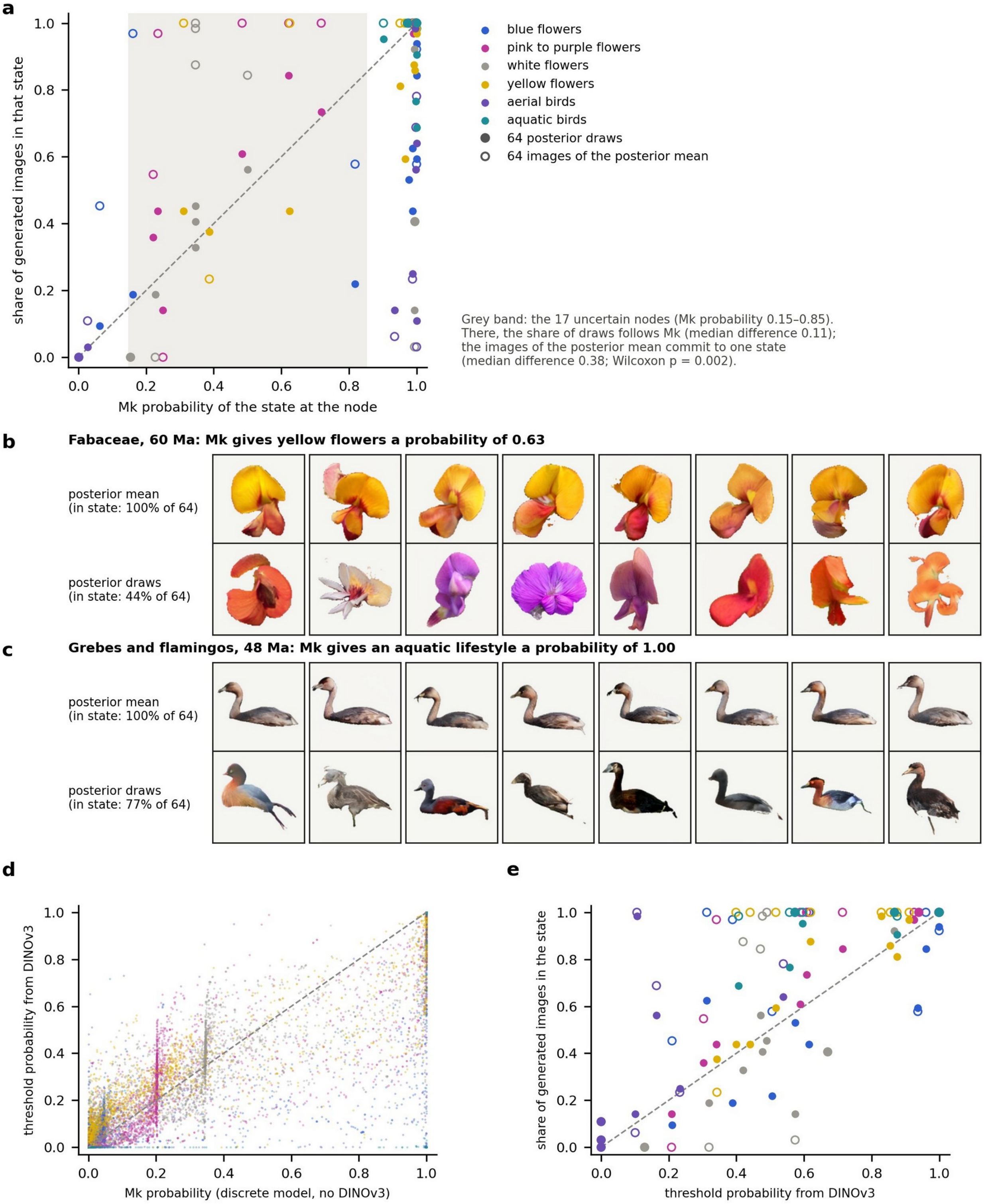


**Supplementary Figure S18. The fan of posterior draws carries discrete uncertainty; the image of the posterior mean commits to one state.** a, For each of 54 nodes chosen from a Markov model of discrete change (Mk) alone (36 for flower colour, 18 for bird lifestyle), Mk probability of the state at the node against the share of generated images in that state, among 64 posterior draws (filled) and 64 images of the posterior mean (open); dashed line: equality; grey band: the 17 uncertain nodes (probability 0.15–0.85). Colour is read from the pixels of each generated image, lifestyle with a linear probe on DINOv3. b, Node of Fabaceae, 60 million years old, where Mk gives yellow flowers a probability of 0.63: eight images of the posterior mean (eight noises), then eight posterior draws. c, Ancestor of grebes and flamingos, 48 million years old: the same. Hold-out generators, step 900,000; all images are generated. d, e, Threshold model read from DINOv3 alone. A linear probe reads each state on the species profiles; at each node, the Brownian posterior of the profile gives the probability that the probe lies beyond its threshold. d, This threshold probability against the Mk probability at every node of at least eight species, for the six traits (Spearman 0.85–0.96; same state at 89–98% of nodes, 97.5–99% where Mk is confident). e, At the 54 nodes of a, share of generated images in the state (filled: posterior draws; open: posterior mean) against the threshold probability.

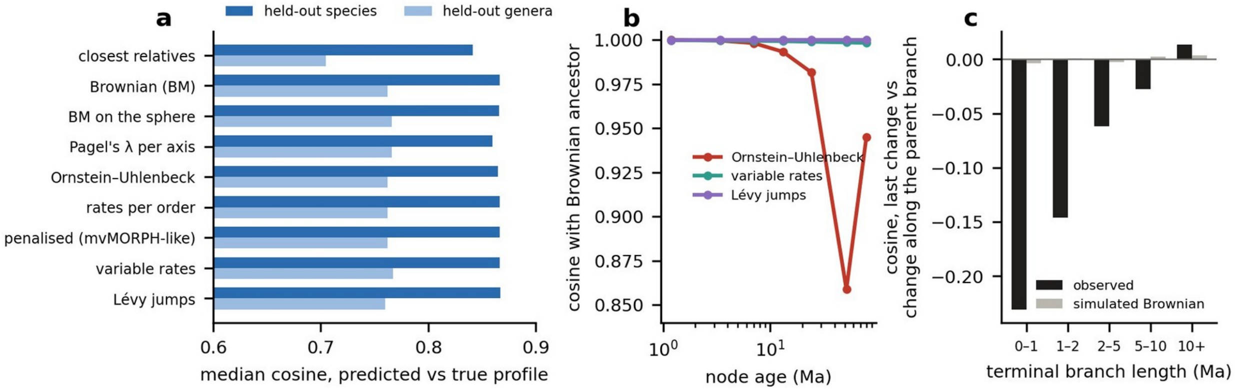


**Supplementary Figure S19. Models of evolution change neither predictions nor ancestors (birds).** a, Median cosine between predicted and true profiles for 265 held-out species and for the 38 species of 10 held-out genera, under nine predictors, from the mean of the closest relatives to Brownian motion and its alternatives. b, Cosine between ancestors reconstructed under Brownian motion and under three alternative models, by node age (6,188 nodes). c, Persistence of direction: mean cosine between the change along a terminal branch and the change along its parent branch, by terminal branch length, observed (2,265 species) and under simulated Brownian motion; negative values mean that the last change partly reverses the previous one.

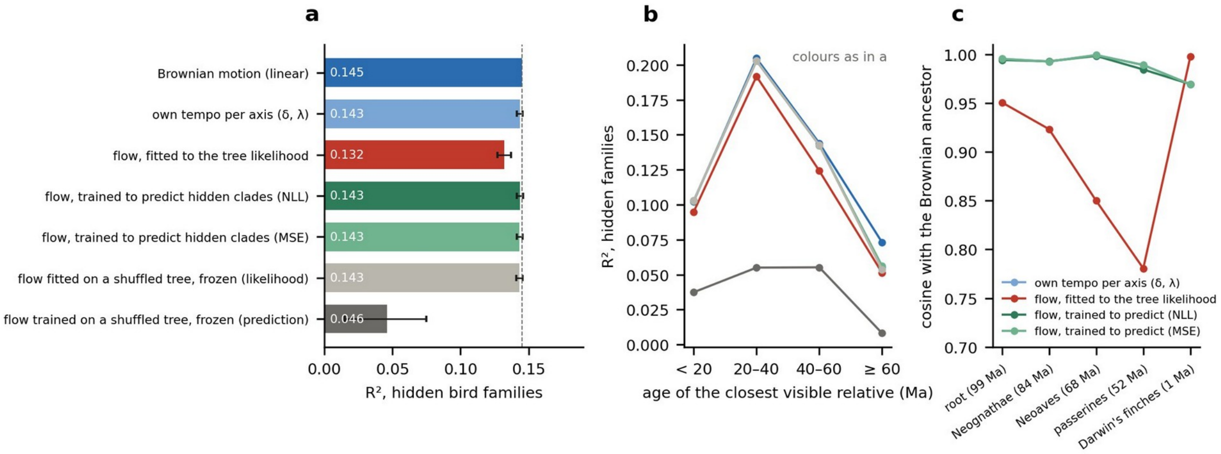


**Supplementary Figure S20. A learned non-linear geometry does not improve ancestors (birds).** A normalising flow (4 layers on the first 64 principal components of the species profiles) maps the DINOv3 space to a space in which evolution is Brownian, with its own tempo per axis (Pagel’s $\delta$, and a nugget that plays the role of Pagel’s $\lambda$); ancestors are reconstructed there and mapped back. a, $R^2$ on hidden bird families (cross-validation by family; error bars: 95% interval of the difference with Brownian motion, by resampling families) for linear Brownian motion, the tempo per axis alone, the flow fitted to the Brownian likelihood of the tree, the flow trained to predict hidden clades (negative log-likelihood or squared error), and two controls: a flow fitted on a tree with shuffled tips and then frozen, which the tempo learned on the true tree simply ignores, and a flow trained to predict on a shuffled tree and then frozen, which destroys the prediction. b, The same $R^2$ against the age of the closest visible relative of the hidden family (colours as in a). c, Cosine between the ancestor reconstructed by each model and the Brownian ancestor at five nodes: only the flow fitted to the likelihood moves deep ancestors, and it predicts worse. Numbers in **Supplementary Table S8**.

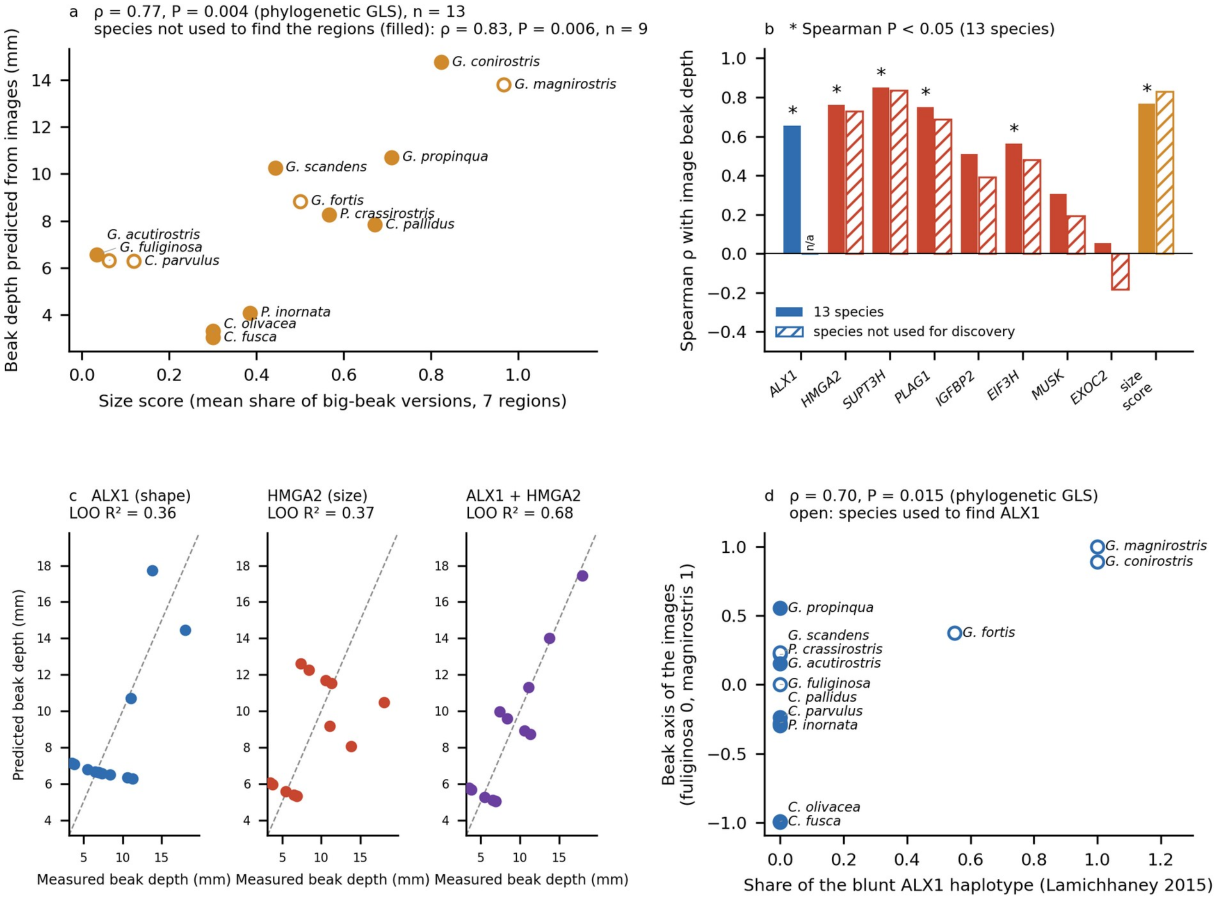


**Supplementary Figure S21. Darwin’s finches: beak genes against beaks seen in images.** Thirteen finch species with a DINOv3 profile; gene frequencies from Lamichhaney et al. 2015 (ALX1, read from their Fig. 3c) and 2016 (seven size regions, read exactly from the colour bins of their Fig. S2A). a, Size score (mean share of the big-beak version at the seven regions) against the beak depth predicted from the images (ridge regression from DINOv3 profiles to AVONET beak depth, trained on all birds except finches). Open circles: species used by Lamichhaney et al. 2016 to find the regions; filled: the nine other species. b, Spearman $\rho$ of each region with the image beak depth, over 13 species (filled) and over the species not used for discovery (hatched; ALX1 has no variation among them, n/a). c, Measured beak depth (AVONET) of each finch predicted with that species left out, by linear regression on ALX1 alone, HMGA2 alone or both; dashed line: perfect prediction. d, Share of the blunt ALX1 haplotype against the beak axis of the images (small ground finch 0, large ground finch 1); open circles: species used to find ALX1. P values marked as phylogenetic are from generalised least squares under Brownian motion on the finch tree.

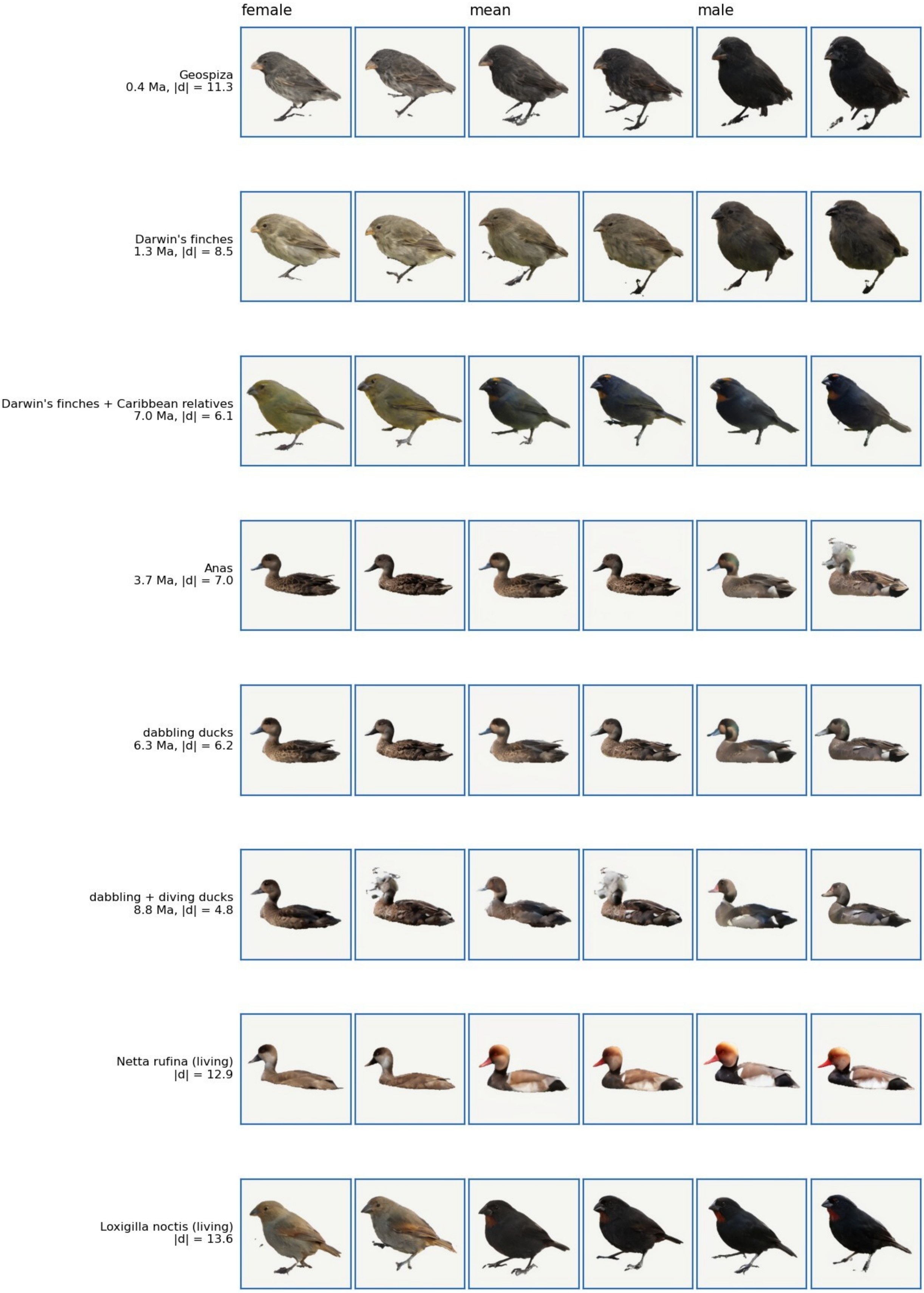

female
mean
male
Geospiza
0.4 Ma, |d| = 11.3
Darwin's finches
1.3 Ma, |d| = 8.5
Darwin's finches + Caribbean relatives
7.0 Ma, |d| = 6.1
Anas
3.7 Ma, |d| = 7.0
dabbling ducks
6.3 Ma, |d| = 6.2
dabbling + diving ducks
8.8 Ma, |d| = 4.8
Netta rufina (living)
|d| = 12.9
Loxigilla noctis (living)
|d| = 13.6

**Supplementary Figure S22. Male and female ancestors.** The difference between the mean male and mean female profiles of a species (sex as annotated on iNaturalist; 919 species with at least three images of each sex) is reconstructed along the tree like the species profile; at an ancestor, half of it is added to the profile (male) or taken from it (female). Rows: ancestors of the ground finches Geospiza (0.4 million years), of Darwin’s finches (1.3), of Darwin’s finches and their Caribbean relatives (7.0), of Anas (3.7), of dabbling ducks (6.3) and of dabbling and diving ducks (8.8); last two rows: two living species, from their true male and female profiles (Netta rufina, Loxigilla noctis). Columns: female, mean, male, two noises each, the same for the three. $|d|$: length of the male–female difference in the DINOv3 space. Hold-out bird generator, step 900,000, reference pose; all images are generated.

### Supplementary tables

**Supplementary Table S1. Images and species at each step.** Harvest steps are detailed in the funnel of **Supplementary Fig. S5**. Kept: one intact bird per image; plant crops of all organs, of which only single flowers and leaves are analysed. Generators: 0.2% of images kept aside for validation are not counted (birds 1,511 and 1,589; plants 21,146 and 21,586); the plant generator holds at most 110 images per species and organ in memory at a time and redraws them during training. Held-out species: 346 bird and 611 plant species. Trees: images before the 10% trimming of each profile; the 20-image threshold applies after trimming (**Supplementary Fig. S7**). Plant cells give flowers / leaves. Other plant objects (inflorescences, rosettes, fruits) train the generator only. Final trees: the trees of the website, never used in a measurement (Supplementary Text, Species of the website and of the generators).

| Step | Bird images | Bird species | Plant images | Plant species |
| --- | --- | --- | --- | --- |
| Harvested from iNaturalist | 1,626,559 | 6,922 | 16,244,545 | 37,784 |
| Kept after filters, with a DINOv3 vector | 769,781 | 6,922 | 10,634,650 | 37,486 |
| … of which flowers / leaves | | | 3,490,879 / 2,132,866 | 30,016 / 27,660 |
| … of which other plant objects (inflorescences, rosettes, fruits), generator training only | | | 5,010,905 | 37,303 |
| Generator, hold-out stage (steps 0–900,000), held-out species excluded | 728,780 | 6,576 | 10,395,436 (5,957,143 at a time) | 36,875 |
| Generator, all-species stage (steps 900,000–1,000,000) | 768,192 | 6,922 | 10,613,064 (6,070,183 at a time) | 37,486 |
| Placed by genetic data in the tree, with images | 700,009 | 6,225 | 1,873,270 / 1,255,619 | 15,488 / 14,305 |
| Tree analyses (≥ 20 images), with held-out species | 699,402 | 6,189 | 1,839,399 / 1,214,731 | 9,849 / 6,971 |
| Tree analyses (≥ 20 images), without held-out species: ancestors | 664,591 | 5,886 | 1,772,167 / 1,178,841 | 9,591 / 6,812 |
| Final trees of the website (≥ 20 images), genetic or taxonomic placement, never used in a measurement | 703,685 | 6,680 (612 by taxonomy) | 2,807,744 / 1,634,817 | 15,562 / 9,754 (5,713 / 2,783 by taxonomy) |

**Supplementary Table S2. Credits of the real images.** Every real (unframed) image in the figures comes from iNaturalist under CC0 or CC BY: 530 images (431 CC BY, 99 CC0) in **Figs 1–3** and **Supplementary Figs S1–S4**, S8, S9 and S13; licences checked against iNaturalist on 27 December 2026, none has since moved to a non-free licence. Supplementary Data 1 gives, for each image, the figure, panel, species, iNaturalist observation (link), licence and author. Generated (framed) images need no credit.

**Supplementary Table S3. Quality of generated images: Fréchet distances, precision and recall.** First three rows of each set: held-out species, never seen by the hold-out generator; 3,000 real images, one crop drawn at random from each of 3,000 distinct iNaturalist images (R1), and 3,000 others from other images (R2); each generated image is drawn, with its own noise, from the DINOv3 vector of one R1 image and compared with R2 (floor: R2 against R1); the final generator, trained on all species, for comparison. Other rows: reference = one real crop of each of 3,000 random training species, exactly as the generator saw it in training (white-background latent, validation photos and, for birds, cut birds left out), decoded on a white background (128 pixels); the two real sets come from different iNaturalist images drawn at random. Distances at equal n; in brackets, between two sets of real crops of the same size (the floor at that n). Precision: share of generated images that fall within the real distribution; recall: share of real images covered by the generated ones (DINOv2 features, $k = 3$ nearest neighbours; Kynkäänniemi et al. 2019). A logistic classifier on Inception-v3 or DINOv2 features separates generated from real crops (training species) in 65–82% of cases (50–51% for two sets of real crops). Birds generated without pose condition.

| Set | Images | n | FID (two real sets) | FD-DINOv2 (two real sets) | Precision | Recall |
| --- | --- | --- | --- | --- | --- | --- |
| Birds | Real, test species: two samples of distinct images | 3,000 | 6.5 | 114 | 0.85 | 0.87 |
| Birds | Generated, test species, each from the DINOv3 vector of one real image (hold-out generator) | 3,000 | 7.0 (6.5) | 132 (114) | 0.78 | 0.89 |
| Birds | Generated, test species, each from the DINOv3 vector of one real image (final generator) | 3,000 | 7.6 (6.5) | 152 (114) | 0.72 | 0.90 |
| Birds | Real, training species: crop of another image of the same species | 3,000 | 7.1 | 108 | 0.88 | 0.87 |
| Birds | Generated, training species, from the profile | 3,000 | 10.8 (7.1) | 157 (108) | 0.96 | 0.63 |
| Birds | Generated, test species, true profile | 606 | 34.6 (27.6) | 819 (588) | 0.95 | 0.45 |
| Birds | Generated, test species, predicted from the tree | 606 | 37.8 (27.4) | 864 (595) | 0.96 | 0.35 |
| Birds | Generated, ancestors < 2 Ma | 200 | 53.9 (52.8) | 1329 (1256) | 0.90 | 0.83 |
| Birds | Generated, ancestors 10–20 Ma | 200 | 57.3 (53.8) | 1310 (1253) | 0.94 | 0.78 |

| Set | Images | n | FID (two real sets) | FD-DINOv2 (two real sets) | Precision | Recall |
| --- | --- | --- | --- | --- | --- | --- |
| Birds | Generated, ancestors > 40 Ma | 95 | 114.2 (74.7) | 2296 (1694) | 0.79 | 0.28 |
| Flowers | Real, test species: two samples of distinct images | 3,000 | 9.9 | 125 | 0.86 | 0.88 |
| Flowers | Generated, test species, each from the DINOv3 vector of one real image (hold-out generator) | 3,000 | 10.5 (9.9) | 146 (125) | 0.84 | 0.89 |
| Flowers | Generated, test species, each from the DINOv3 vector of one real image (final generator) | 3,000 | 10.5 (9.9) | 144 (125) | 0.85 | 0.88 |
| Flowers | Real, training species: crop of another image of the same species | 3,000 | 10.9 | 130 | 0.89 | 0.88 |
| Flowers | Generated, training species, from the profile | 3,000 | 14.7 (10.9) | 165 (130) | 0.95 | 0.78 |
| Flowers | Generated, test species, true profile | 516 | 63.7 (48.4) | 1012 (762) | 0.90 | 0.58 |
| Flowers | Generated, test species, predicted from the tree | 516 | 63.7 (48.3) | 1043 (758) | 0.91 | 0.52 |
| Flowers | Generated, ancestors < 2 Ma | 200 | 84.3 (83.3) | 1371 (1322) | 0.93 | 0.83 |
| Flowers | Generated, ancestors 10–20 Ma | 200 | 84.1 (81.5) | 1382 (1327) | 0.91 | 0.69 |
| Flowers | Generated, ancestors > 40 Ma | 200 | 99.9 (84.5) | 1600 (1345) | 0.94 | 0.33 |
| Leaves | Real, test species: two samples of distinct images | 3,000 | 8.5 | 85 | 0.84 | 0.84 |
| Leaves | Generated, test species, each from the DINOv3 vector of one real image (hold-out generator) | 3,000 | 9.1 (8.5) | 100 (85) | 0.84 | 0.84 |
| Leaves | Generated, test species, each from the DINOv3 vector of one real image (final generator) | 3,000 | 9.0 (8.5) | 99 (85) | 0.84 | 0.83 |
| Leaves | Real, training species: crop of another image of the same species | 3,000 | 9.2 | 94 | 0.87 | 0.84 |
| Leaves | Generated, training species, from the profile | 3,000 | 19.5 (9.2) | 169 (94) | 0.96 | 0.57 |

| Set | Images | n | FID (two real sets) | FD-DINOv2 (two real sets) | Precision | Recall |
|---|---|---|---|---|---|---|
| Leaves | Generated, test species, true profile | 318 | 72.4 (51.6) | 874 (671) | 0.95 | 0.38 |
| Leaves | Generated, test species, predicted from the tree | 318 | 79.0 (51.6) | 899 (678) | 0.98 | 0.35 |
| Leaves | Generated, ancestors < 2 Ma | 200 | 72.9 (63.6) | 914 (858) | 0.95 | 0.62 |
| Leaves | Generated, ancestors 10–20 Ma | 200 | 71.6 (64.2) | 929 (869) | 0.97 | 0.57 |
| Leaves | Generated, ancestors > 40 Ma | 200 | 76.2 (64.9) | 1023 (870) | 0.96 | 0.39 |

**Supplementary Table S4. Phylogenetic signal and prediction of held-out species in three image spaces.** The same crops in every space (up to 16 per species, decoded from the stored latents); 128 principal components of the species means. K_mult: multivariate K (in brackets, its mean over 999 permutations of the tips; $P \leq 0.008$ in every row). r: correlation of the distances between species with those of DINOv3 (3,000 random species). Held-out species (5 random folds) and held-out families (5 folds of whole families): median cosine between predicted and true profiles, centred on the training mean, for the Brownian prediction from the tree and for the mean of the closest visible relatives; gain of the tree and its 95% interval (bootstrap over species). Cosines are lower than in **Fig. 3a** because these profiles rest on at most 16 crops per species.

| Set | Space | K_mult (shuffled tips) | r with DINOv3 distances | Held-out species: tree / closest relatives (gain, 95% CI) | Held-out families: tree / closest relatives (gain, 95% CI) |
|---|---|---|---|---|---|
| Birds | DINOv3 | 0.201 (0.036) | 1.00 | 0.796 / 0.757 (+0.039, 0.037 to 0.041) | 0.390 / 0.322 (+0.068, 0.064 to 0.072) |
| Birds | MAE (no labels) | 0.129 (0.036) | 0.27 | 0.682 / 0.618 (+0.063, 0.059 to 0.068) | 0.339 / 0.276 (+0.063, 0.057 to 0.070) |
| Birds | Simple colour + shape | 0.094 (0.036) | 0.18 | 0.626 / 0.552 (+0.074, 0.071 to 0.077) | 0.311 / 0.254 (+0.057, 0.052 to 0.062) |
| Flowers | DINOv3 | 0.011 (0.002) | 1.00 | 0.756 / 0.708 (+0.048, 0.046 to 0.050) | 0.171 / 0.130 (+0.041, 0.038 to 0.044) |
| Flowers | MAE (no labels) | 0.010 (0.002) | 0.35 | 0.652 / 0.610 (+0.042, 0.037 to 0.047) | 0.117 / 0.109 (+0.008, −0.000 to 0.017) |
| Flowers | Simple colour + shape | 0.005 (0.002) | 0.18 | 0.511 / 0.442 (+0.069, 0.065 to 0.072) | 0.110 / 0.094 (+0.016, 0.012 to 0.021) |

| Set | Space | K_mult (shuffled tips) | r with DINOv3 distances | Held-out species: tree / closest relatives (gain, 95% CI) | Held-out families: tree / closest relatives (gain, 95% CI) |
| --- | --- | --- | --- | --- | --- |
| Leaves | DINOv3 | 0.008 (0.002) | 1.00 | 0.664 / 0.606 (+0.059, 0.056 to 0.061) | 0.250 / 0.220 (+0.030, 0.025 to 0.035) |
| Leaves | MAE (no labels) | 0.003 (0.002) | 0.28 | 0.378 / 0.315 (+0.063, 0.056 to 0.069) | 0.111 / 0.097 (+0.013, 0.004 to 0.023) |
| Leaves | Simple colour + shape | 0.004 (0.003) | 0.07 | 0.271 / 0.202 (+0.069, 0.065 to 0.072) | 0.082 / 0.068 (+0.014, 0.010 to 0.019) |

**Supplementary Table S5. Coverage of the 95% posterior intervals on held-out species.** Each held-out species is predicted by the Brownian model of the ancestors; its residual is projected on the 20 leading axes of the evolutionary covariance. Coverage per axis: share of axes where the true profile lies inside the 95% interval (0.95 if calibrated). Joint coverage: share of species whose whole residual lies inside the 95% region. Mean $z^2$: 1 if calibrated, above 1 if the intervals are too narrow, below 1 if they are too wide. Species at random are grouped by the age of their closest visible relative.

| Set | Held out | Closest visible relative (Ma) | n | Coverage per axis | Joint coverage | Mean $z^2$ |
| --- | --- | --- | --- | --- | --- | --- |
| Birds | species at random | 0–2 | 1,392 | 0.81 | 0.46 | 3.14 |
| Birds | species at random | 2–5 | 2,030 | 0.93 | 0.76 | 1.10 |
| Birds | species at random | 5–10 | 1,633 | 0.96 | 0.91 | 0.75 |
| Birds | species at random | 10–20 | 695 | 0.98 | 0.99 | 0.50 |
| Birds | species at random | 20–40 | 121 | 1.00 | 1.00 | 0.29 |
| Birds | species at random | >40 | 15 | 1.00 | 1.00 | 0.12 |
| Birds | whole families | all | 5,886 | 0.98 | 0.96 | 0.57 |
| Birds | test species | all | 303 | 0.92 | 0.78 | 1.21 |
| Flowers | species at random | 0–2 | 3,511 | 0.93 | 0.84 | 1.91 |
| Flowers | species at random | 2–5 | 2,445 | 1.00 | 1.00 | 0.15 |
| Flowers | species at random | 5–10 | 1,706 | 1.00 | 1.00 | 0.09 |
| Flowers | species at random | 10–20 | 1,114 | 1.00 | 1.00 | 0.06 |
| Flowers | species at random | 20–40 | 536 | 1.00 | 1.00 | 0.03 |
| Flowers | species at random | >40 | 279 | 1.00 | 1.00 | 0.02 |
| Flowers | whole families | all | 9,591 | 1.00 | 1.00 | 0.03 |
| Flowers | test species | all | 258 | 0.96 | 0.90 | 0.75 |
| Leaves | species at random | 0–2 | 1,693 | 0.90 | 0.76 | 2.08 |

| Set | Held out | Closest visible relative (Ma) | n | Coverage per axis | Joint coverage | Mean $z^2$ |
| --- | --- | --- | --- | --- | --- | --- |
| Leaves | species at random | 2–5 | 1,613 | 1.00 | 1.00 | 0.29 |
| Leaves | species at random | 5–10 | 1,436 | 1.00 | 1.00 | 0.16 |
| Leaves | species at random | 10–20 | 1,046 | 1.00 | 1.00 | 0.09 |
| Leaves | species at random | 20–40 | 686 | 1.00 | 1.00 | 0.05 |
| Leaves | species at random | >40 | 338 | 1.00 | 1.00 | 0.03 |
| Leaves | whole families | all | 6,812 | 1.00 | 1.00 | 0.03 |
| Leaves | test species | all | 159 | 0.99 | 0.97 | 0.42 |

**Supplementary Table S6. How far lineages can be trusted under three calculations of the uncertainty and two thresholds: an order of magnitude, not a measurement.** Horizon of a training species: age of the last ancestor, going back along its lineage, whose uncertainty / distinctness ratio stays below the threshold (0 when its first ancestor already fails). Recalibrated: posterior standard deviation of each node multiplied by the factor that the error of held-out species predicts from its posterior variance (**Supplementary Table S5**; Materials and Methods). Distinct ancestors: share of all internal nodes below the threshold, and of those older than 10 million years. Pagel’s $\lambda = 0.95$: ancestors reconstructed with part of the variance of each species proper to its tip, the model that best predicts held-out species by leave-one-out (**Result 4**). Model: the Brownian reconstruction used throughout. In simulations with known ancestors, the Brownian intervals are right or slightly wide whether the truth is Brownian or $\lambda$, those of $\lambda = 0.95$ too narrow when it is Brownian, and the recalibrated ones too narrow in plants (Supplementary Text). Across these calculations the median horizon ranges from 1 to 34 million years in birds and from 0 to 58 in plants.

| Set | Uncertainty | Threshold | Median horizon, Ma (quartiles) | Species with at least one trusted ancestor | Distinct ancestors | Distinct, older than 10 Ma |
| --- | --- | --- | --- | --- | --- | --- |
| Birds | Model | 1 | 23 (23–29) | 99% | 97% | 88% |
| Birds | Model | 0.5 | 10 (5–14) | 83% | 76% | 29% |
| Birds | Recalibrated | 1 | 18 (15–30) | 99% | 96% | 82% |
| Birds | Recalibrated | 0.5 | 1 (0–5) | 55% | 42% | 6% |
| Birds | Pagel’s $\lambda = 0.95$ | 1 | 34 (34–68) | 100% | 99% | 98% |
| Birds | Pagel’s $\lambda = 0.95$ | 0.5 | 18 (16–23) | 95% | 92% | 71% |
| Flowers | Model | 1 | 8 (4–13) | 83% | 76% | 25% |
| Flowers | Model | 0.5 | 0 (0–3) | 51% | 42% | 0% |
| Flowers | Recalibrated | 1 | 34 (26–48) | 98% | 95% | 83% |
| Flowers | Recalibrated | 0.5 | 3 (0–6) | 67% | 57% | 8% |

| Set | Uncertainty | Threshold | Median horizon, Ma (quartiles) | Species with at least one trusted ancestor | Distinct ancestors | Distinct, older than 10 Ma |
| --- | --- | --- | --- | --- | --- | --- |
| Flowers | Pagel’s $\lambda = 0.95$ | 1 | 45 (38–58) | 99% | 97% | 90% |
| Flowers | Pagel’s $\lambda = 0.95$ | 0.5 | 20 (10–28) | 91% | 86% | 55% |
| Leaves | Model | 1 | 11 (5–18) | 83% | 75% | 41% |
| Leaves | Model | 0.5 | 0 (0–3) | 48% | 38% | 2% |
| Leaves | Recalibrated | 1 | 21 (12–45) | 95% | 87% | 71% |
| Leaves | Recalibrated | 0.5 | 0 (0–1) | 32% | 24% | 6% |
| Leaves | Pagel’s $\lambda = 0.95$ | 1 | 58 (40–90) | 99% | 97% | 93% |
| Leaves | Pagel’s $\lambda = 0.95$ | 0.5 | 18 (7–34) | 85% | 81% | 60% |

**Supplementary Table S7. Models of evolution compared (birds).** Scores are median cosines between predicted and true species profiles, both taken relative to the mean of all species: held-out species and whole held-out genera (never used to fit any model), and every training species hidden in turn (with $R^2$). Last column: cosine between the ancestors of the model and the Brownian ancestors over the 6,188 internal nodes, by node age (**Fig. 4b**). Best score of each column in bold.

| Model | What it assumes | Reference | Held-out species | Whole genera | Each species hidden in turn | Ancestors vs Brownian |
| --- | --- | --- | --- | --- | --- | --- |
| Brownian (M0) | random drift, same rate everywhere and in every direction | Felsenstein 1985, Am. Nat. 125:1–15 | **0.87** | 0.76 | 0.85 ($R^2$ 0.67) | reference |
| Brownian on the sphere (M0·E1) | only the direction of appearance evolves, not its magnitude | this study (Brownian motion on the hypersphere) | **0.87** | **0.77** | 0.85 ($R^2$ 0.62) | not computed |
| Pagel’s $\lambda$ per axis (M1) | each of the 50 main axes keeps its own share of tree signal ($\lambda$ 0.90–1) | Pagel 1999, Nature 401:877–884 | 0.86 | **0.77** | 0.85 ($R^2$ 0.67) | not computed |

| Model | What it assumes | Reference | Held-out species | Whole genera | Each species hidden in turn | Ancestors vs Brownian |
|---|---|---|---|---|---|---|
| Ornstein–Uhlenbeck | drift pulled back towards an optimum | Hansen 1997, Evolution 51:1341–1351; Butler & King 2004, Am. Nat. 164:683–695 | **0.87** | 0.76 | 0.85 ($R^2$ 0.67) | ≥ 0.98 below 40 Ma; 0.86 at 40–70 Ma (half-life 40 Ma) |
| Rates per order (M2) | each bird order evolves at its own speed | O’Meara et al. 2006, Evolution 60:922–933 | **0.87** | 0.76 | 0.85 ($R^2$ 0.67) | not computed |
| Penalised multivariate Brownian (PEN) | the 1,024 dimensions co-evolve; their evolutionary covariance is estimated and shrunk towards identity | Clavel, Aristide & Morlon 2019, Syst. Biol. 68:93–116 (mvMORPH); our implementation | **0.87** | 0.76 | 0.85 ($R^2$ 0.67) | not computed |
| Variable rates per branch (VAR) | each branch has its own rate, estimated from the change along it and shrunk towards the mean | Venditti, Meade & Pagel 2011, Nature 479:393–396; Castiglione et al. 2018, Methods Ecol. Evol. 9:974–983 (RRphylo); our implementation | **0.87** | **0.77** | **0.86 ($R^2$ 0.68)**[1] | ≥ 0.998 at every age |
| Brownian with rare jumps (JUMP) | drift plus sudden jumps on a few branches (Lévy process) | Landis, Schraiber & Liang 2013, Syst. Biol. 62:193–204; Landis & Schraiber 2017, PNAS 114:13224–13229; our implementation | **0.87** | 0.76 | **0.86 ($R^2$ 0.68)**[1] | ≥ 0.999 at every age; crown of Darwin’s finches moved by 0.57 posterior SD |
| Extended lineage direction (T1b) | change keeps its direction along a lineage | this study | 0.83 | — | 0.82 | not computed |

[1] Branch rates and jumps are estimated from all training species, including the one hidden in turn: this column slightly favours VAR and JUMP; the held-out species and whole genera are clean. The original mvMORPH package (version 1.2.1; penalised likelihood with ridge penalty, measurement error estimated), fitted on the same 5,886 training species, gives the same predictions: Brownian 0.866 for held-out species (whole genera 0.762); early burst 0.866 (0.762), because its rate is estimated at zero, which is Brownian motion; Ornstein–Uhlenbeck 0.866 (0.764; half-life 91 Ma); Pagel’s $\lambda = 0.91$, 0.850 (0.765). The exact leave-one-out over all training species (**Result 4**; Supplementary Text, Simulated evolution) slightly prefers $\lambda = 0.95$ in all three sets ($R^2$ 0.675 against 0.671 in birds), but on the held-out species of this table the same $\lambda$ predicts birds slightly worse (median cosine 0.862 against 0.867, as with mvMORPH) and plants slightly better (0.878 against 0.875 in flowers, 0.879 against 0.873 in leaves): a gain of this size changes from one test to the next.

**Supplementary Table S8. Normalising flows against Brownian motion (birds; Supplementary Fig. S20).** Hidden bird families, cross-validation by family: $R^2$, difference with Brownian motion and its 95% interval (resampling families), median cosine between predicted and true profiles, and share of species predicted closer than by Brownian motion. Right: cosine between the ancestor of each model and the Brownian ancestor at four of the five nodes of **Supplementary Fig. S20**c (at Neognathae, 84 Ma: 0.993 for the tempo per axis and the two flows trained to predict, 0.923 for the flow fitted to the likelihood). Held-out test species (never used): $R^2$ 0.669 under Brownian motion and 0.665 for every flow.

| Model | $R^2$, hidden families | Difference with Brownian (95% interval) | Median cosine | Species closer than Brownian | Root (99 Ma) | Neoaves (68 Ma) | Passerines (52 Ma) | Darwin’s finches (1 Ma) |
|---|---|---|---|---|---|---|---|---|
| Brownian motion (linear) | **0.145** | — | 0.373 | — | 1 | 1 | 1 | 1 |
| Own tempo per axis ($\delta$, $\lambda$) | 0.143 | −0.002 (−0.004 to 0.000) | 0.372 | 45% | 0.995 | 0.999 | 0.989 | 0.969 |
| Flow fitted to the tree likelihood | 0.132 | −0.013 (−0.018 to −0.008) | 0.364 | 35% | 0.951 | 0.850 | 0.781 | 0.998 |
| Flow trained to predict hidden clades (NLL) | 0.144 | −0.001 (−0.004 to 0.001) | 0.374 | 48% | 0.994 | 0.998 | 0.985 | 0.969 |
| Flow trained to predict hidden clades (MSE) | 0.143 | −0.002 (−0.004 to 0.001) | 0.373 | 44% | 0.995 | 0.999 | 0.989 | 0.969 |
| Control: flow fitted on a shuffled tree, frozen | 0.143 | −0.002 (−0.004 to 0.000) | 0.372 | 45% | — | — | — | — |
| Control: flow trained to predict on a shuffled tree, frozen | 0.046 | −0.099 (−0.130 to −0.070) | 0.211 | 22% | — | — | — | — |
